# Protein language model classification of microbial and viral small proteins uncovers phage antimicrobial peptides and entericidins

**DOI:** 10.64898/2026.12.06.769917

**Authors:** Brayon J. Fremin, Ryan S. Wu, Natalee I. Guerra, Carlotta Ronda

## Abstract

Small proteins encoded by bacteria and phages remain largely unexplored because their short, divergent sequences evade conventional annotation, and existing classifiers require flanking nucleotide context. We developed the MiniProt Suite, protein-embedding classifiers using amino acid sequence alone, comprising MetaMiniProt and PhageMiniProt, the first small-protein classifier trained specifically on phage sequences. MetaMiniProt classifies 17.4 million Global Microbial SmORF Catalog clusters, while PhageMiniProt uncovers 2.62 million viral candidates in IMG/VR 4.0, with 28.5% predicted secreted or membrane-associated. PhageMiniProt reveals 34,811 candidate antimicrobial peptides, including 10,858 lacking identical matches in published AMP catalogs, and 818 entericidin-family proteins, the first entericidins reported in any virus; expression in *Escherichia coli* confirms strong toxicity for a novel antimicrobial and three of four entericidins. In the early-life gut virome, it maps 21,325 clusters with age-associated richness and phage antimicrobial matches across 1,013 infant samples. Our open models, catalogs, and web interface accelerate bioactive small-protein discovery.

## Introduction

Bacteriophages (phages) are the most abundant biological entities on Earth^1^ and shape bacterial populations across environmental and host-associated ecosystems, including the human microbiome^2^. They also provide tools for biotechnology and antimicrobial therapy^3^. Small proteins encoded by small open reading frames (smORFs; ≤50 amino acids) contribute to phage–host interactions^4^. Their short length and lack of conserved domains complicate gene prediction and functional assignment^5–7^.

Comparative genomics of metagenomes^4,8^ and nucleotide-context classifiers such as SmORFinder^9^ have expanded microbial smORF discovery, including in phage-associated sequences^5^. Yet small genes are estimated to be roughly three times more prevalent in phages than in their prokaryotic hosts^5^, and phage genomes are highly divergent and mosaic^10^, so stringent classification thresholds^11^ often limit recall. High mutation rates^12^ and frequent horizontal gene transfer^13^ further expand this sequence diversity.

This diversity motivates the development of phage-specific prediction models^14^ that can recognize a wide range of sequence features^15^. Experimental characterization remains limited: ribosome profiling and mass spectrometry can confirm translation^16^, but their cost and sampling requirements limit coverage^17^. Most predicted phage small proteins lack functional characterization^18^. Here we develop a protein-sequence classifier that complements nucleotide-context methods^9^ by scoring short candidates from an upstream ORF caller^19^ using protein embeddings.

Phage small proteins represent a rich reservoir of bioactive molecules^20–22^ whose roles in bacterial physiology and host-associated ecosystems remain largely untested^23^. Here we present the MiniProt Suite as an open community resource for exploring this sequence space, comprising MetaMiniProt for microbial small proteins and PhageMiniProt, the first small-protein classifier trained specifically on phage sequences. We classify 17.4 million microbial clusters in the Global Microbial SmORF Catalog (GMSC), nominate 2.62 million viral candidates across IMG/VR 4.0, evaluate their coding support and ecological distributions, and experimentally validate novel antimicrobial peptides and the first viral entericidin-family proteins. Finally, applying PhageMiniProt to the early-life human gut virome connects this global catalog directly to a developing host-associated ecosystem.

## Results

### Development and benchmarking of the MiniProt Suite

The MiniProt Suite comprises MetaMiniProt for microbial small proteins and PhageMiniProt for phage-derived sequences (**Fig. 1a**). MetaMiniProt uses curated subsets of the datasets developed for SmORFinder. PhageMiniProt uses positive examples from the Fremin gp40K catalog and biological negative controls curated to remove coding signatures, gp40K homology and known protein domains (**Methods**). Both models embed protein sequences using ESM-2^24^ and apply gradient-boosted classification with XGBoost^25^ to short candidates generated by modified MetaProdigal^26^ (**Fig. 1b**).

**Figure 1.**
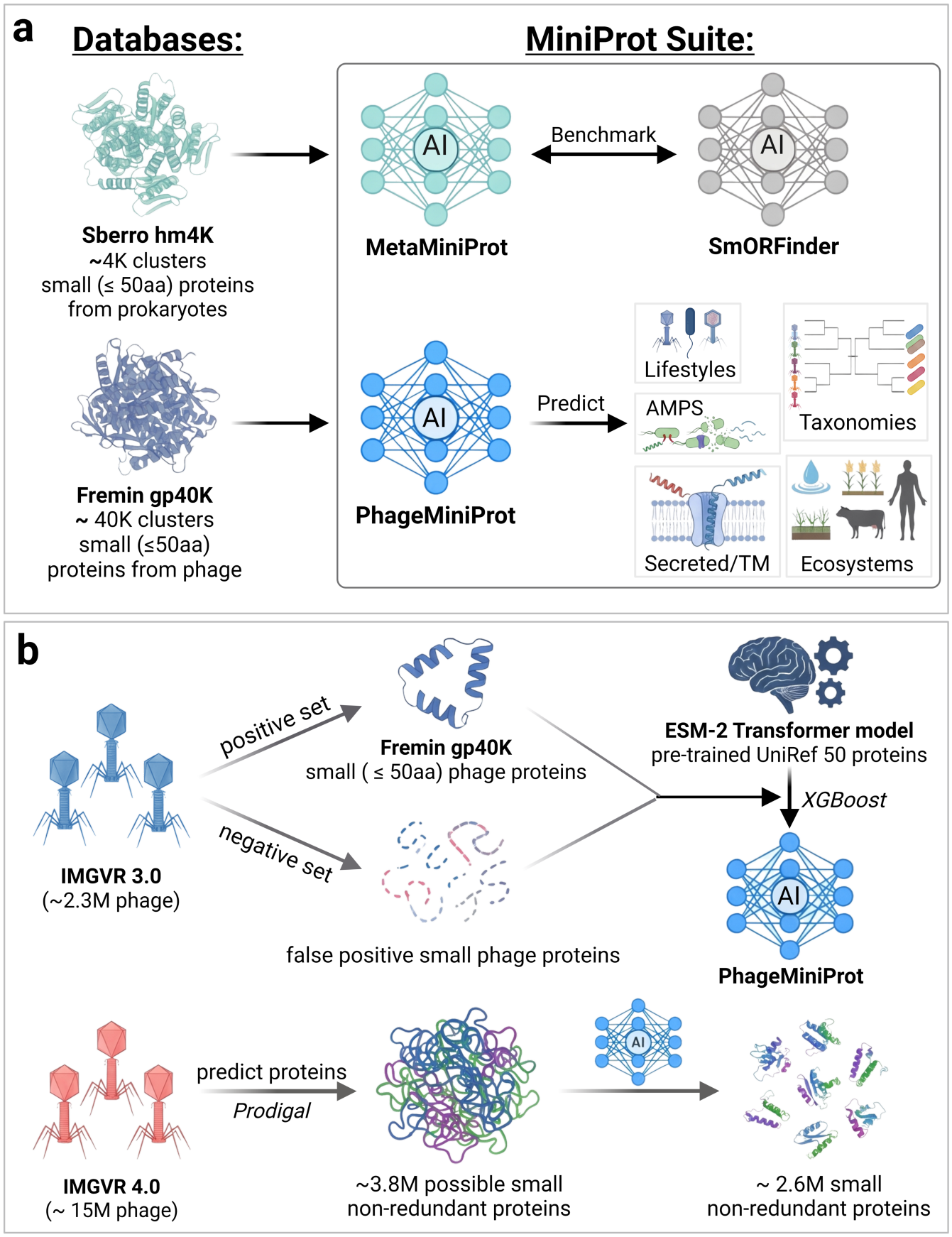
The MiniProt suite enables large-scale classification of small proteins. a. Overview of the MiniProt suite, featuring MetaMiniProt benchmarked against SmORFinder and PhageMiniProt applied for large-scale classification of small phage proteins, including analyses of phage and host taxonomy, phage lifestyle, ecosystem distribution, and predicted functional features. b. Workflow of PhageMiniProt development, integrating ESM-2 embeddings with gradient-boosted classification for small-protein candidate classification, and its application to the IMG/VR 4.0 database for large-scale classification of phage-encoded small-protein candidates.

On the original SmORFinder benchmark, the protein-based approach achieved validation recall of 0.967, F1 of 0.973 and ROC-AUC of 0.998. On a deduplicated, rebalanced benchmark without artificial negatives, these metrics were 0.922, 0.889 and 0.954, respectively (**Methods**). Across approximately 444,000 Human Microbiome Project II (HMP-II) clusters, MetaMiniProt recovered 32,393 of 38,686 SmORFinder calls and nominated 120,443 additional clusters (**Extended Data Fig. 1a**). At matched call volume, MetaMiniProt had a higher domain-assignment rate (2.9% versus 2.5%; *P* approximately 0.0002) and recovered more unique domain superfamilies (60.4% versus 44.1%; *P* = 1.3 × 10^−9^; Extended **Data Fig. 1b**).

MetaMiniProt-unique predictions also had higher mean AlphaFold pLDDT scores than SmORFinder-unique sequences (69.3 versus 67.3; Cohen’s *d* = 0.16; **Extended Data Fig. 1c**). Because pLDDT reflects structural confidence rather than coding status^27^, we next benchmarked both classifiers against 164 EcoCyc-validated *E. coli* K-12 MG1655 proteins, where MetaMiniProt recovered 30 validated proteins among 36 calls compared with 16 among 17 default SmORFinder calls and 41 among 91 predictions from Davin et al.^28^. The two classifiers performed similarly after matching stringency (**Extended Data Fig. 1d**). Seven reference proteins were identical to training sequences.

MetaMiniProt was also applied to approximately 44 million small-gene clusters from the Global Microbial SmORF Catalog (GMSC)^8^, classifying 17.4 million (39.5%) as model-positive. RNAcode support was enriched among positive calls (4.7% versus 2.2%; odds ratio approximately 2.16; *P* < 10^−300^; **Extended Data Fig. 1e**). Because MetaMiniProt operates directly on amino acid sequences, it can score protein-only catalogs such as GMSC directly, whereas nucleotide-based classifiers requiring flanking genomic context cannot.

### PhageMiniProt expands phage small protein discovery

To capture the distinct phage smORF repertoire, we trained PhageMiniProt on gp40K-derived positives and curated biological negatives. To our knowledge, it is the first small-protein classifier trained specifically on phage sequences. Across 10-fold cross-validation, mean accuracy was 83.0%, precision 83.4%, recall 96.0% and F1 89.27%. On an independent cluster-disjoint holdout, PhageMiniProt exceeded MetaMiniProt in accuracy (80.2% versus 74.9%), precision (82.9% versus 81.5%), recall (92.3% versus 85.4%) and F1 (87.3% versus 83.4%). ROC-AUC was 0.8090 (95% confidence interval, 0.801–0.817) versus 0.7191 (0.710–0.728; Δ = 0.090, *P* < 0.001) and AUPRC was 0.9119 (0.907–0.916) versus 0.8585 (0.853–0.865; Δ = 0.053, *P* < 0.001; stratified paired bootstrap, **Extended Data Fig. 2**).

Modified MetaProdigal was applied to IMG/VR 4.0^29^, permitting ORFs as short as 15 bp. Across 15,722,824 contigs, proteins of at most 50 amino acids yielded 8,369,494 smORFs and 3,852,225 unique sequences after deduplication. PhageMiniProt classified 2,624,517 (68.1%) as model-positive (**Fig. 1b and Supplementary Data 1**). Of these, 813,945 matched gp40K by BLASTp-short under the specified length and significance criteria; 1,810,572 lacked a qualifying hit. A comparison with GMSC^8^ identified 1,032,322 overlapping sequences, linking predictions in that broader microbial catalog to viral genomic context.

Model-positive candidates were enriched for three complementary forms of coding support (**Fig. 2**). Pfam^30^ domains were assigned to 99,974/2,624,517 positive candidates (3.80%) versus 14,469/1,227,708 negative candidates (1.18%; *P* < 10^−200^, Cohen’s *h* approximately 0.18). Among homologs in paired human gut metagenomic and metatranscriptomic data^31^, transcriptional support occurred for 53.5% of positive candidates versus 42.7% of negative candidates (*n* = 9,242 and 2,298; *P* approximately 10^−20^, *h* approximately 0.22). MetaRibo-Seq^32^ support occurred for 17,267/39,235 positive homologs (44.0%) versus 1,428/5,606 negative homologs (25.5%; *P* < 10^−1^^50^, *h* approximately 0.39). These comparisons support enrichment for coding and expressed small proteins among model-positive calls.

**Figure 2.**
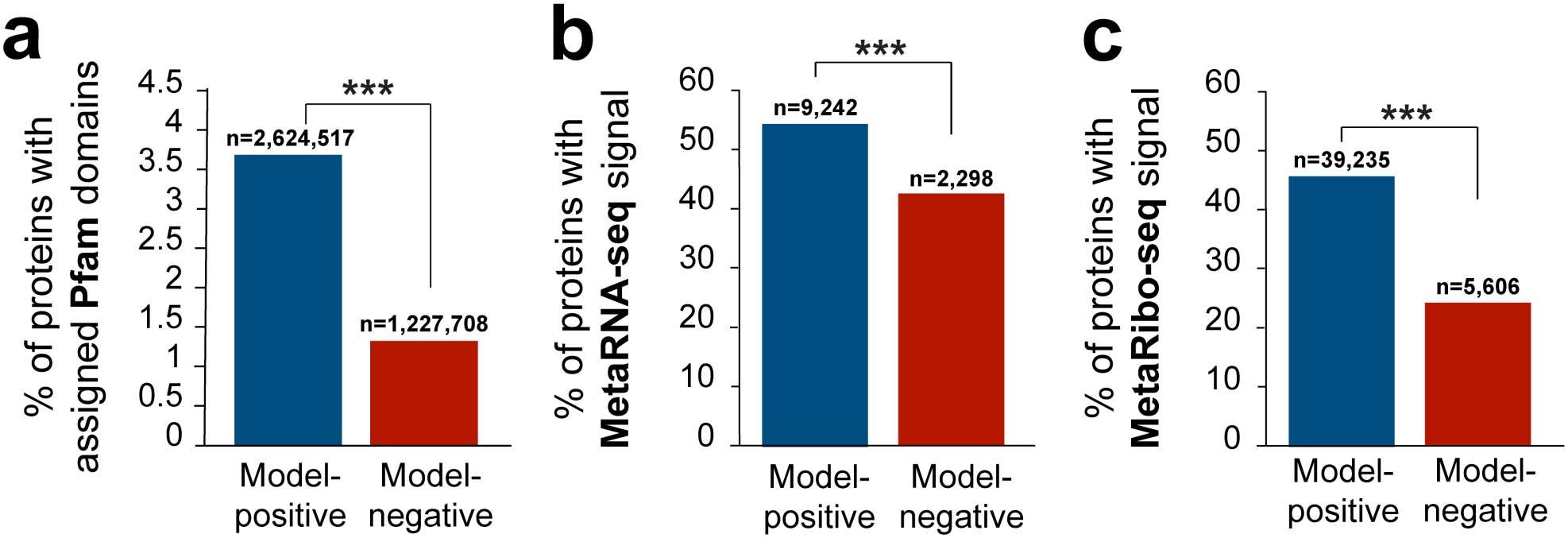
Model-positive phage candidates are more likely to contain Pfam domains, be transcribed, and be translated. **a.** Proportion of proteins encoded by model-positive versus model-negative phage genes containing Pfam domains. **b.** Proportion of genes predicted to be transcribed in model-positive versus model-negative categories. **c.** Proportion of genes predicted to be translated in model-positive versus model-negative categories.

### Ecological and functional organization of the small protein catalog

To map how these 2.62 million viral small proteins are distributed across environments, lifestyles, and hosts, we integrated IMG/VR ecological and taxonomic metadata. Candidates spanned aquatic (1,730,833), terrestrial (296,389), human (148,760), other animal (137,735), plant (94,492), engineered (108,905) and other ecosystems (107,403; **Fig. 3a and Supplementary Data 2**). Predicted lifestyles were virulent for 1,683,022 candidates (64.1%), temperate for 725,775 (27.7%) and inconclusive for 215,720 (8.2%). Rarefaction of unique sequences did not saturate, reflecting unsampled diversity alongside strain variation and possible sequencing error. Most candidates were assigned to Heunggongvirae (2,458,727), with smaller contributions from other viral kingdoms. Host assignments linked 214,999 candidates to bacteria and 2,259 to archaea; 2,407,259 remained unassigned (**Fig. 3b**). Thus, the annotated host range includes both bacterial and archaeal viruses.

**Figure 3.**
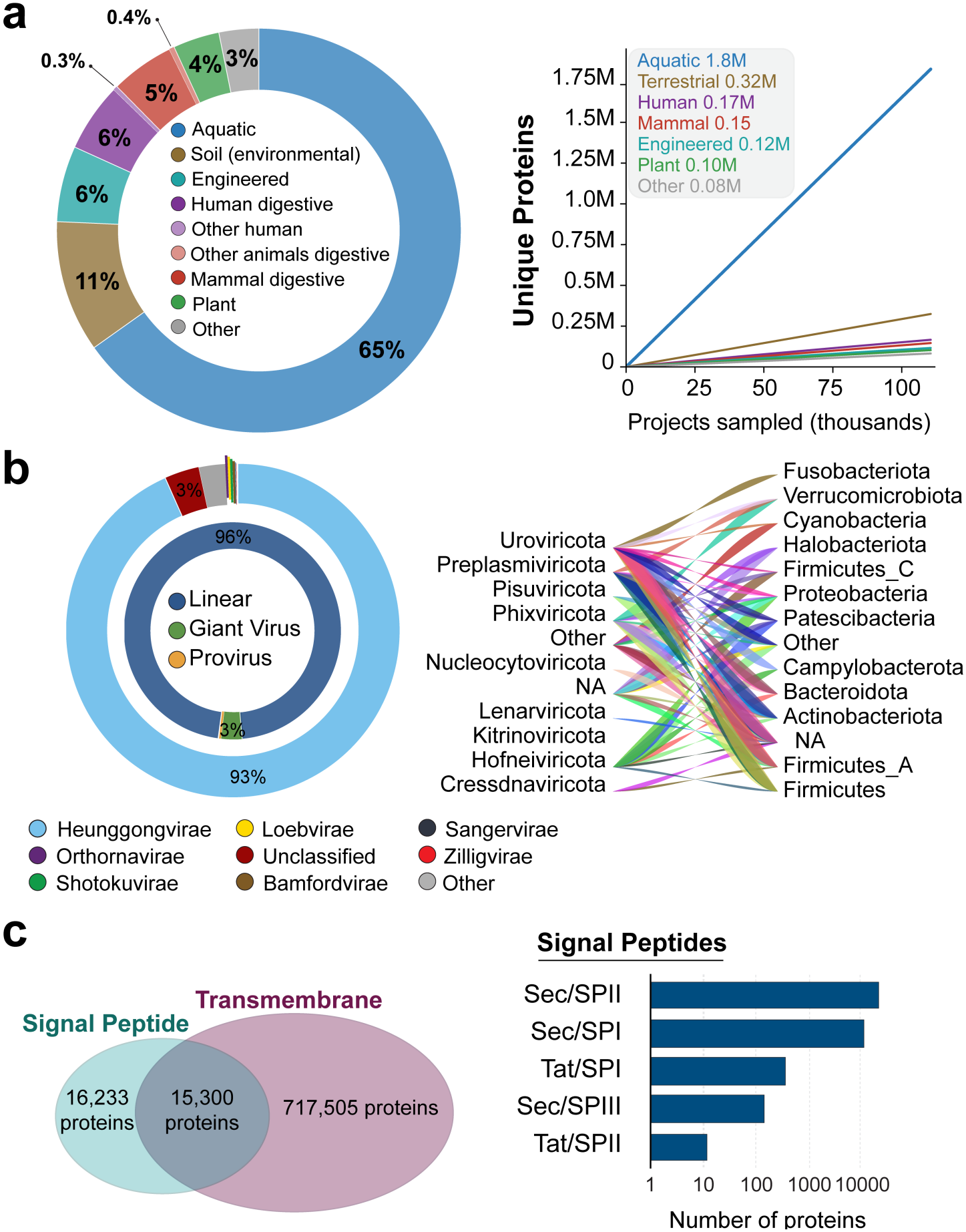
Metadata of phage-encoded small proteins. **a.** Pie chart and rarefaction curve displaying the distribution and saturation of small proteins across ecosystems. **b.** Pie chart and ribbon diagram displaying taxonomic distribution of viruses and hosts of small proteins. **c.** Venn diagram and histogram showing proteins predicted to encode secretory or transmembrane features and the types of signal peptides predicted.

SignalP-6.0^33^ and TMHMM^34^ predicted signal peptides, transmembrane helices or both in 749,038 candidates (28.5%): 16,233 had signal peptides only, 717,505 had transmembrane helices only and 15,300 had both (**Fig. 3c and Supplementary Data 4**). These features provide a way to prioritize potentially secreted and membrane-associated small proteins for functional investigation.

Clustering at 50% amino acid identity over at least 95% alignment length produced 1,486,719 clusters of proteins ranging from 10 to 50 amino acids (**Extended Data Fig. 3a,b**). Singletons accounted for 78.5% of clusters. The largest cluster contained 3,182 unique sequences, lacked a known function and occurred across environmental ecosystems and predicted lifestyles. Pfam domains were assigned to 55,941 clusters (3.8%), most commonly Zn_Beta_Ribbon (9,488 clusters) and the antitoxin-associated Met_repress clan (**Extended Data Fig. 3c**). Foldseek searches matched only 270 cluster representatives to the Protein Data Bank (**Supplementary Data 5**), leaving most of the catalog without a functional assignment.

Among 23,612 clusters with at least ten sequences, sharing was greatest between aquatic and terrestrial ecosystems (1,638 clusters) and human and other animal microbiomes (541 clusters); 54 clusters occurred across all major ecosystems (**Extended Data Fig. 4a**). Most large clusters occurred in both temperate and virulent phages (16,964), while 5,865 and 742 were exclusive to virulent and temperate phages, respectively (**Extended Data Fig. 4b**). These distributions can reflect lifestyle-associated gene content and dataset composition^35^. Most clusters were restricted to Heunggongvirae or a single assigned host phylum, while some crossed viral kingdoms or multiple host phyla (**Extended Data Fig. 5**).

### Independent smORFs nominate antimicrobial peptides for experimental testing

Because short, membrane-active proteins are a major class of microbial effectors, we next mined the 2.62 million phage candidates for antimicrobial peptides (AMPs) using Macrel^36^, identifying 34,811 candidate AMPs (**Fig. 4 and Supplementary Data 6**). Of these, 10,858 (31.2%) lacked an identical sequence in AMPSphere^37^ or the other AMP resources examined^38^. These candidates originate from predicted smORFs rather than fragments excised from larger proteins. Most host-assigned AMP clusters were restricted to one phylum (**Fig. 4a**). Species-level associations included *Clostridioides difficile* (23 candidates), *E. coli* (17), *Lactiplantibacillus plantarum* (13), *Staphylococcus haemolyticus* (9) and *Staphylococcus aureus* (8; **Fig. 4b**). Candidate sequences occurred alongside AMPSphere sequences in the sequence-tree visualization and were predominantly associated with Uroviricota (**Fig. 4c**).

**Figure 4.**
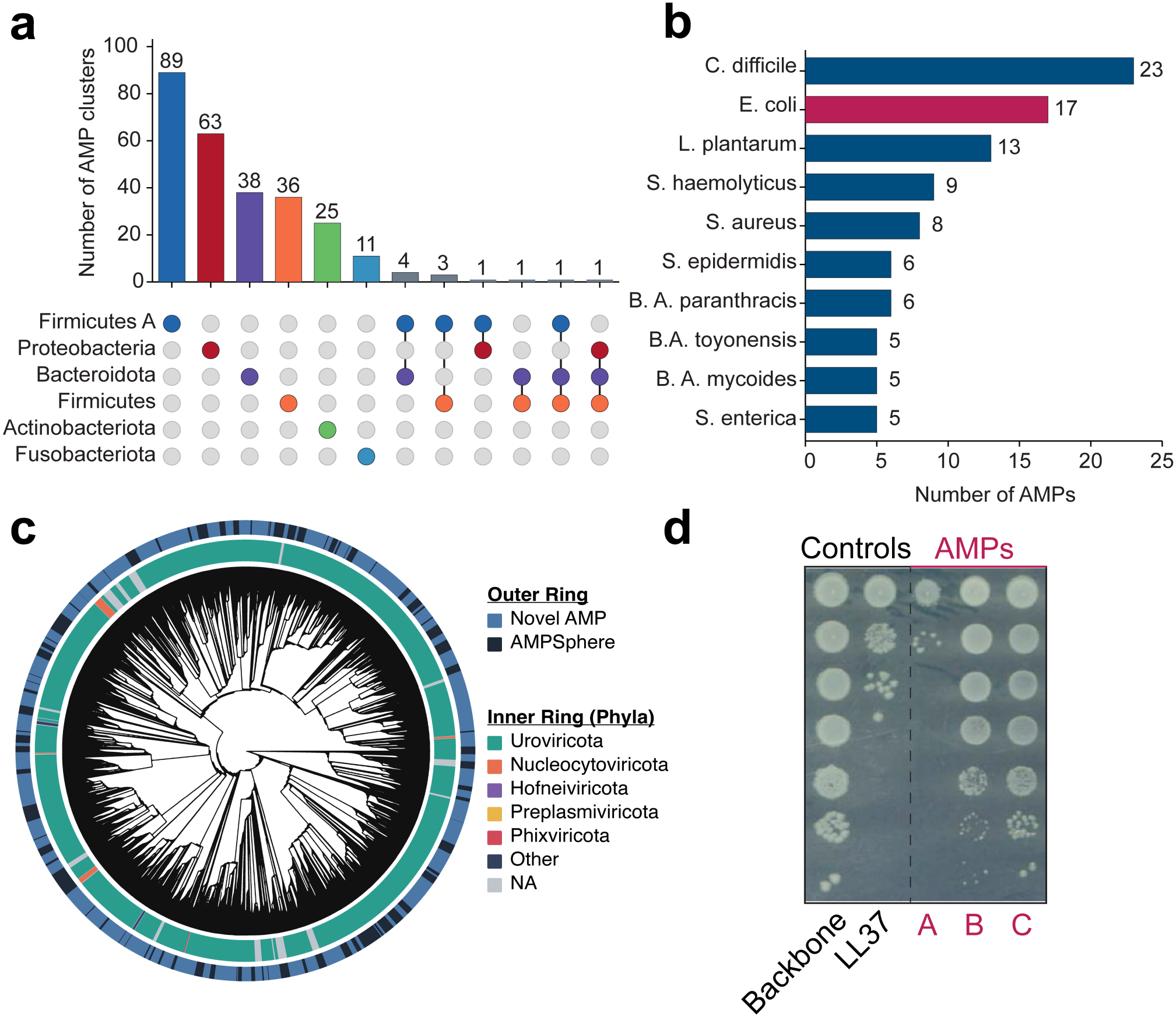
Identification of antimicrobial peptides (AMPs) among small phage-encoded proteins. **a.** UpSet plot showing the distribution of AMPs across host taxonomies, highlighting their prevalence in specific host groups. **b.** Bar plot of the top 10 species with ≥5 AMPs by number of AMPs found in phages with species-level host assignment. **c.** Sequence tree illustrating 34,811 small proteins with predicted antimicrobial activity, annotated with their presence in the AMPSphere database and associated phage phyla taxonomy. **d.** Serial dilution assay of intracellular toxicity for candidate phage AMPs. *E. coli* cultures expressing each candidate peptide (A-C) or controls (empty-vector backbone; LL-37 positive control) were serially diluted tenfold and spotted onto the inducing medium. Each spot represents bacterial growth at one dilution; fewer spots indicate greater toxicity. n = 3 independent biological experiments. Additional paired induced and uninduced assays are shown in **Extended Data** Fig. 8.

We selected three candidates from nine novel Macrel-positive sequences associated with *E. coli*-infecting phages: AMP_A (score 0.653) and two candidates near the classification threshold, AMP_B (0.505) and AMP_C (0.525). Upon intracellular expression in *E. coli* K-12 MG1655, AMP_A caused strong toxicity, whereas B and C produced small-colony phenotypes without the same reduction in growth (**Fig. 4d**). Under identical induction conditions, AMP_A limited growth to the 10^−1^ dilution, two tenfold dilutions below LL-37 (10^−3^). The growth defects observed upon induction were reduced or absent on paired uninduced plates (**Extended Data Fig. 8**).

### Signal peptide analysis identifies entericidin family proteins in phages

Because 28.5% of phage candidates carried predicted secretion or membrane signals, we next focused on secreted proteins and scored predicted mature peptides after SignalP cleavage using AmPEP. Human-associated phage proteins were less often AmPEP-positive than the global comparison set within both temperate (36.6% versus 48.3%; odds ratio 0.62, *P* < 10^−6^) and virulent groups (40.4% versus 51.8%; odds ratio 0.63, *P* < 10^−7^; **Fig. 5a**). Signal-peptide-bearing MetaMiniProt predictions from HMP-II had a similar AmPEP-positive fraction to human phage predictions (37.4% versus 38.4%; *P* = 0.97), consistent with an ecosystem-level compositional association.

**Figure 5.**
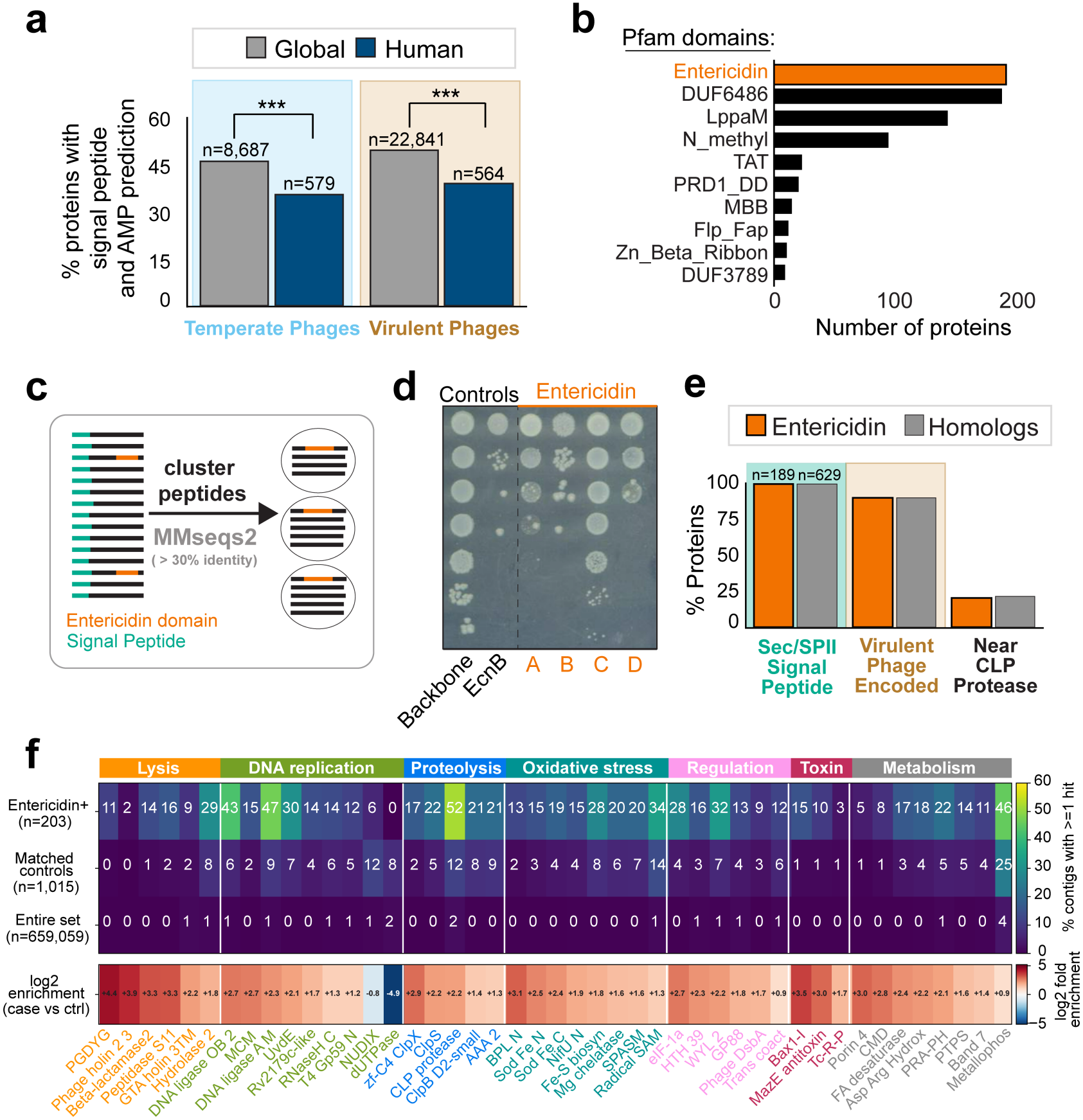
Analysis of proteins with signal peptides reveals ecosystem-specific and diverse functions, including functional entericidins**. a.** Percentage of proteins with a predicted signal peptide that are also predicted to be antimicrobial peptides (AMPs), shown globally (gray) and in the human ecosystem (blue), separately for temperate and virulent phage-encoded proteins. Brackets denote Fisher’s exact tests (*** P < 0.001). Sample sizes (n) are shown above each bar. **b.** Number of proteins assigned to the ten most prevalent Pfam domains among the signal peptide-containing proteins. The entericidin domain, the most prevalent with an assigned function, is highlighted in orange. **c.** Schematic of the clustering workflow. Peptides carrying a signal peptide (teal) and, in some cases, an entericidin domain (orange) were clustered with MMseqs2 at >30% sequence identity, yielding clusters of related peptides (ovals). **d.** Spot assay of *E. coli* expressing the backbone-only control, EcnB, or entericidins A-D, plated as serial dilutions (top to bottom). n = 3 independent biological experiments. **e.** Percentage of entericidins (orange) and entericidin homologs (gray) that contain a Sec/SPII signal peptide, are encoded by virulent phages, or are found near Clp Protease. Sample sizes: n = 189 entericidins, n = 629 homologs. **f.** Pfam domains enriched or depleted on entericidin-positive contigs (n = 203) relative to length-, quality- and host-matched controls (n = 1,015) and all high-quality IMG/VR contigs (n = 659,059), grouped by function. Cell values are the percentage of contigs with at least one hit, and the lower strip shows log₂ enrichment in cases versus controls. Additional paired induced and uninduced assays are shown in **Extended Data** Fig. 8.

Entericidin was the most common functionally annotated Pfam domain among signal-peptide-bearing candidates (189 proteins; **Fig. 5b**). Entericidins were originally described in *E. coli* as a toxin–antitoxin family associated with membrane destabilization^39^, with subsequent studies identifying additional functions^40^ and roles in outer-membrane vesicle biology^41^. All 189 candidates had a predicted Sec/SPII signal peptide. Clustering predicted mature peptides at 30% identity identified another 629 sequences that lacked the domain but clustered with domain-containing proteins (**Fig. 5c**). Because bacterial EcnA and EcnB are homologous, sequence similarity alone cannot assign toxin or antitoxin function to these 818 candidates.

Four candidates spanning three N-terminal scaffold classes were tested in *E. coli* (**Fig. 5d**). A had the greatest similarity to mature EcnB (63%); B and C belonged to the EcnA/EcnB-containing family and differed at nine residues, including W17F; D was more divergent (44% similarity to EcnB) and marginally more antitoxin-like by sequence. A, B and D were toxic, whereas C was not toxic in this assay. D limited growth to the 10^−2^ dilution, one step earlier than bacterial EcnB (10^−3^; empty vector, 10^−6^). Toxic candidates had predicted amphipathic moments of at least 0.50, compared with 0.43 for C. These results demonstrate toxicity for selected entericidin-family proteins and show that sequence similarity to an antitoxin does not determine activity. Paired uninduced plates showed growth across the entericidin constructs, supporting an induction-associated phenotype (**Extended Data Fig. 8**).

Because entericidins have not, to our knowledge, been reported previously in viruses, we next verified their viral origin and examined their genomic context. Of the 818 candidates, 203 resided on high-confidence viral contigs assessed by geNomad^42^, including 178 with estimated host contamination below 5% by CheckV^43^. The entericidin domain was strongly enriched in virulent phages (164 occurrences versus 20 in temperate phages and 5 unclassified; adjusted *P* = 1.39 × 10^−12^; **Extended Data Fig. 6**), with no obvious cognate antitoxin annotated nearby. Both canonical and divergent candidates carried Sec/SPII signals, occurred in Caudoviricetes, and shared conserved genomic neighborhoods (**Fig. 5e**). Clp protease domains occurred within 2 kb of 39/189 canonical and 136/629 divergent candidates, compared with a 1% background frequency (303/31,533). Because Clp proteases can degrade bacterial antitoxins^44^, this proximity points to a potential proteolytic mechanism for regulating viral entericidin activity.

A population-scale analysis compared 203 entericidin-positive contigs with 1,015 matched controls and 659,059 high-confidence IMG/VR contigs (**Fig. 5f and Methods**). Entericidins were located in internal auxiliary-gene regions without adjacent annotated holins or endolysins. Clp protease was both proximal and enriched, occurring on 52.2% of case contigs versus 11.7% of matched controls (odds ratio 8.2). ClpS, ClpX and Band-7 were also enriched, together with more distant domains associated with replication, repair, regulation and metabolism (**Supplementary Data 7**). These associations motivate the hypothesis that proteolysis modulates entericidin activity.

### Application to the early life gut virome

To examine how phage small proteins behave within a developing human ecosystem, we applied PhageMiniProt to approximately 82,000 genomes from the Early-Life Gut Virome (ELGV)^45^, identifying 40,738 model-positive sequences grouped into 21,325 clusters (**Fig. 6a and Supplementary Data 8**). Common Pfam assignments were Phage XkdX, HTH 3, DUF6906, RHH 1 and RHH 5. Only 2,055 clusters (9.6%) contained more than three unique sequences. Among delivery-mode-associated records, 5,409 clusters were unique to cesarean-born infants, 9,337 to vaginally delivered infants and 2,699 were shared.

**Figure 6.**
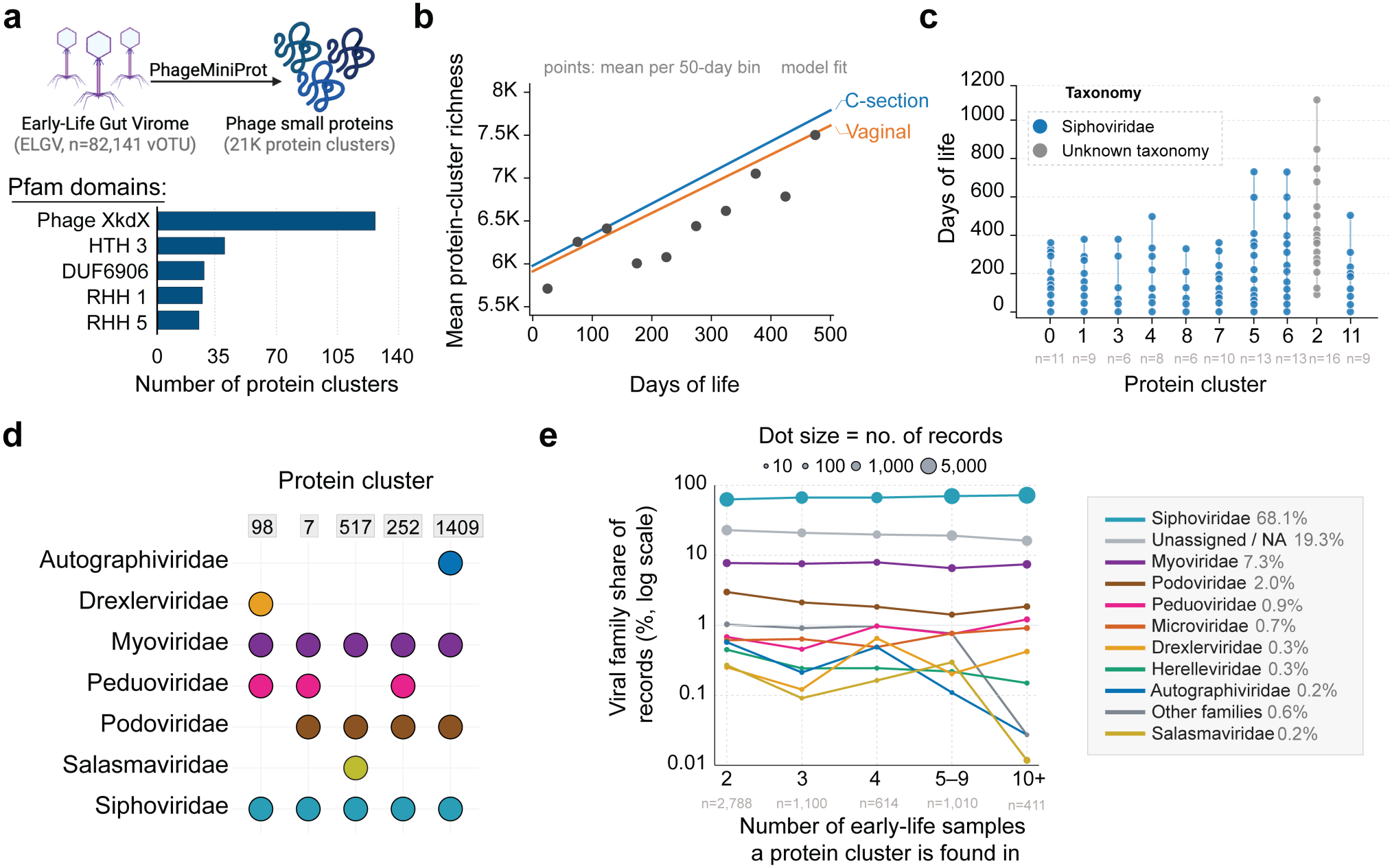
Prediction of small phage proteins across phage taxa and early-life samples**. a.** Schematic and bar chart showing prediction of small phage genes from ELGV and the top 5 assigned Pfam domains for these proteins. **b.** Scatter plot of mean protein-cluster richness per 50-day bin against days of life (DOL), with linear mixed model fits shown separately for C-section and vaginally delivered infants; the model revealed a significant positive effect of DOL on richness. **c.** Temporal distribution of the ten most prevalent small-protein clusters across infant development sorted by number of individuals with the cluster; vertical bars show the range of days of life (DOL) when each cluster was observed, with individual protein detections as dots; colors indicate dominant viral taxa. **d.** Dot plot of protein clusters detected in at least four phage family labels reported in ELGV. e. Line plot showing, for each phage family, its percentage share of records as a function of the number of early-life samples in which a small-protein cluster is detected.

A linear mixed-effects model for the first 500 days of life showed a positive age association with cluster richness (β = 3.621, s.e. = 0.495, *P* < 0.001; Fig. 6b). Neither the birth-mode main effect (β = −65.798, s.e. = 119.438, *P* = 0.582) nor the age-by-birth-mode interaction (β = −0.222, s.e. = 0.607, *P* = 0.714) was significant. Thus, richness increased with infant age in this model without a detectable difference in trajectory between delivery modes.

Prevalent clusters showed distinct temporal distributions (**Fig. 6c**). Cluster 0 was detected in 170 infants across 186 proteins from birth through day 361; Cluster 2 was detected after day 90 through day 1,106 across 42 infants. These descriptive spans extend beyond the 500-day modeling window. Five clusters occurred across at least four family labels reported in ELGV (**Fig. 6d,e**). Only Cluster 252 had an assigned function, as a YoaK-family small membrane protein; the remaining clusters provide candidates for investigating conserved functions in the early-life virome.

Of the ELGV clusters, 134 contained a sequence identical to a predicted phage AMP and 327 contained a homolog at 50% identity over at least 95% alignment, spanning 1,013 infant samples. Of 178 identical proteins, 169 lacked an identical AMPSphere entry. These proteins had fewer Pfam assignments than the ELGV catalog overall (3.4% versus 8.7%; odds ratio 0.36, *P* = 0.009), with PSMbeta as the only recurrent domain. No entericidins were detected: none carried PF08085, and none exceeded 42% identity to the characterized phage entericidins. These comparisons connect the global resource to candidate bioactive proteins occurring in infant gut viromes.

## Discussion

This study makes a largely uncharacterized fraction of the phage genome accessible to experimental investigation. We developed the MiniProt Suite, a set of protein-embedding classifiers that require only protein sequences, and extended it with PhageMiniProt, which, to our knowledge, is the first model trained specifically on phage small proteins. At matched stringency, MetaMiniProt assigns protein domains at a higher rate than SmORFinder and recovers substantially more distinct domain superfamilies on shared bacterial benchmarks. Because it uses protein sequences rather than nucleotide context, it also enables analysis of protein-cluster catalogs, such as GMSC, that are inaccessible to tools requiring genome assemblies. PhageMiniProt specializes in the denser and more diverse phage small open reading frame (smORF) repertoire. Applied to IMG/VR 4.0, it identified 2.62 million model-positive candidates. Orthogonal evidence, including Pfam domains, metatranscriptomic support, and MetaRibo-Seq evidence of translation, was enriched among model-positive relative to model-negative candidates, supporting the conclusion that the classifier enriches for genes that are transcribed and translated.

Of the 2,624,517 small proteins classified by PhageMiniProt, 749,038 (28.5%) contained a predicted signal peptide, a transmembrane helix or both. Membrane-associated phage proteins have largely been characterized within the lysis cassette, including holins, spanins and related proteins. The catalog expands the set of candidates for investigating such functions, including the AMPs and entericidins examined here. Although topology prediction assigns localization rather than function^21^, it provides a basis for narrowing millions of candidates to experimentally tractable groups.

The catalog provides candidates for functional testing, including predicted antimicrobial peptides. Macrel identified 34,811 candidate AMPs among model-positive proteins, including 10,858 absent as identical sequences from AMPSphere^37^. Previously described phage antimicrobials have included peptides computationally excised from larger endolysins, peptidoglycan hydrolases and tail complexes^46^, or proteins characterized individually^47^. The candidates described here originate from predicted independent smORFs and largely lack recognizable domains. To assess measurable phenotypes, we tested three novel Macrel candidates by inducible intracellular expression. AMP_A caused strong toxicity, limiting growth two tenfold dilutions below LL-37 under the same expression conditions. Two candidates near the classification threshold produced small-colony phenotypes. Testing synthetic peptides exogenously will be needed to determine whether AMP_A also acts extracellularly, compare potency at matched concentrations, and define its host range.

To our knowledge, entericidins had not previously been reported in viruses. Among proteins carrying predicted signal peptides, entericidin was the most common Pfam domain with an assigned function. Bacterial entericidins, including EcnA and EcnB, are lipoproteins of a toxin–antitoxin family involved in membrane integrity. Clustering identified 629 divergent entericidin-like peptides in addition to 189 domain-positive candidates. Three of four tested candidates were toxic to *E. coli*, including a divergent candidate limiting growth one tenfold dilution below native EcnB.

To investigate the biological roles of these entericidin-like peptides beyond isolated toxicity, we examined their genomic context. Co-occurrence with Clp protease domains, together with enrichment in virulent phages, suggests a possible connection between toxin activity and proteolytic regulation. One hypothesis is that phages have acquired a host module whose activity is modulated through degradation of a host or paralog antitoxin or through control of toxin abundance. Direct genetic tests during phage infection will be needed to determine whether viral Clp proteases control entericidin abundance or degrade host antitoxins. Candidate D illustrates this complexity, as it was toxic despite being more antitoxin-like by sequence. Experimental validation is therefore required to distinguish functions within this homologous family.

PhageMiniProt links small-protein predictions to the viral communities in which they occur. Among 21,325 clusters from the early-life gut virome, 134 contained a sequence identical to a predicted phage AMP and 327 contained a homolog, spanning 1,013 infant samples. Entericidins were not detected by the searches used here. Domain assignments were dominated by DNA-binding regulatory folds, including helix–turn–helix and ribbon–helix–helix families, together with the PBSX prophage protein XkdX. This functional profile differs from the structural and metabolic domains prevalent in environmental phages and identifies candidates for studying early-life microbial communities.

Prevalent clusters displayed distinct temporal distributions. The most widespread cluster was detected from birth through the first year, whereas others were first observed after three months and detected into later childhood. Richness increased with age, with no significant birth-mode main or interaction effect in the model used. Fewer than one in ten ELGV clusters contained more than three unique sequences, consistent with a sparsely sampled gene repertoire. Longitudinal cohorts with matched sequencing depth and subject-level modeling will help clarify how individual-specific phage small proteins persist across childhood.

Several practical boundaries frame how these predictions should be interpreted. Both classifiers score candidates generated by an upstream ORF caller, so EcoCyc recall reflects MetaProdigal’s callable set (with model-positive IMG/VR proteins spanning 10 to 50 amino acids), and training positives drawn from curated resources such as Fremin gp40K may favor previously recoverable families. Consequently, both biases likely result in an underestimation of true viral small-protein diversity, making our 2.62 million predictions a conservative lower bound, consistent with the unsaturated rarefaction curves in IMG/VR and the infant gut. Because enrichment statistics were computed at the sequence level across large, partially correlated catalogs, effect sizes should be weighed alongside *p*-values. Experimental validation so far also covers only a small fraction of the catalog; coupling these prioritized predictions with high-throughput ribosome profiling, proteomics, and multiplexed functional assays will be essential to map their mechanisms at scale^48^.

The MiniProt Suite, including PhageMiniProt as the first small-protein classifier trained specifically on phage sequences, provides a sequence-only framework that brings microbial and viral small proteins into reach across assembled genomes, metagenomes, and protein-only catalogs. By combining global-scale discovery in IMG/VR and the early-life human gut virome with experimental validation of novel phage AMPs and the first viral members of the entericidin toxin–antitoxin family, this resource demonstrates that phage smORFs are a rich, largely untapped reservoir of bioactive peptides. All trained classifiers, annotated catalogs, and an interactive web interface are openly available to support functional discovery and antimicrobial development across the microbiology community.

## Methods

### Bacterial strains and growth conditions

*Escherichia coli* K-12 MG1655 was used for all expression and toxicity experiments. Transformants were maintained on LB supplemented with kanamycin (50 µg/mL) and grown at 37 °C, 250 rpm. Strain construction and induction are described under “Intracellular toxicity assays”.

### Curation of training sequences

To train the model effectively, well-curated positive and negative examples of small open reading frames (smORFs) in phages were compiled. Positive examples were sourced from the ∼40K small gene clusters in Fremin gp40K database^5^, which contains small genes from phages. Protein sequences were clustered at 50% amino acid identity over ≥95% alignment length (CD-HIT^49^, parameters: -c 0.5 -aL 0.95 -s 0.95) and duplicates were removed from the clusters. While there was a total of 287,445 positive examples, positives were subsampled to up to 3 random representatives per cluster across 41,761 clusters, yielding 120,499 usable positive sequences after deduplication and filtering.

For the negative set, we followed a multi-step curation approach. Initially, Fremin et al. identified 2,290,724 potential smORFs from 2,377,994 viral contigs in the IMG/VR 3.0 database^50^. These smORFs were clustered into 633,684 small gene clusters using CD-HIT^49^ (parameters: -n 2 -p 1 -c 0.5 -d 200 -M 50000 -l 5 -s 0.95 –aL 0.95 –g 1). From the clusters not overlapping with Fremin gp40K, three additional filtering steps were performed: First, clusters with fewer than 4 genes, clusters with more than 90% average pairwise identity among 4-7 genes, and those with RNAcode^51^ p-values < 0.3 were removed. Second, clusters showing significant homology to the Fremin gp40K (E-value < 1e-3) were filtered out using Diamond^52^. Third, clusters with significant Pfam-A release 30 domain predictions^30^ (full-sequence E-value < 10^−3^) were excluded using hmmscan^53^ (HMMER v3.3.2).

This filtering resulted in 31,667 negative clusters that lacked evolutionary signatures of coding potential, showed no homology to the Fremin gp40K, and contained no known protein domains. After removing duplicate proteins, these clusters contained 42,683 protein sequences, which constituted the negative set. This resulted in a 2.82:1 positive-to-negative ratio.

### Protein sequence embeddings

Protein sequence embeddings were generated using the pre-trained ESM-2 Transformer model^24^. The specific variant employed, esm2_t6_8M_UR50D, produces 320-dimensional embeddings and balances computational efficiency with strong performance. First, protein sequences were read from a user-provided FASTA file. Sequence identifiers were extracted from FASTA headers to ensure consistent tracking throughout processing. Second, sequences were tokenized and processed in batches using the FastaBatchedDataset class, which dynamically adjusted batch sizes based on a maximum token limit of 4096 and an additional allowance of one token per sequence. Third, embeddings were computed as the mean of non-padding token embeddings, with sequences truncated to a maximum of 1022 tokens. Embeddings were extracted from the final layer.

### Model training and benchmarking

Protein sequence embeddings were generated from separate FASTA files corresponding to positive (target) and negative (control) classes. Embeddings were concatenated into a single feature matrix (*X*) and assigned binary class labels (*y*), with 1 denoting positive and 0 denoting negative membership. Stratified sampling was used to address class imbalance during cross-validation. The data were first divided into training and independent holdout test set in a 90:10 split. The archived split mapping contains no shared recorded cluster IDs between training and holdout. A cluster-aware train/holdout split was created by sorting clusters by size in descending order and greedily assigning each entire cluster to whichever split (90% train, 10% holdout) needed more sequences, keeping the recorded clusters disjoint between training and holdout.

Model training was performed using gradient-boosted decision trees implemented with the XGBoost framework. For PhageMiniProt, hyperparameters were set to 1000 estimators, a learning rate of 0.05, and a maximum tree depth of 8, balancing model expressiveness with generalizability. For MetaMiniProt, hyperparameters were set to 100 estimators, a learning rate of 0.05, and a maximum tree depth of 8. Within the combined training and validation set, a stratified 10-fold cross-validation procedure was applied. For each fold, the model was trained on 90% of the split and evaluated on the remaining 10%, and performance metrics were averaged across folds to provide robust estimates of generalization performance.

Model performance was quantified using accuracy, precision, recall, F1 score, and the area under the receiver operating characteristic curve (ROC-AUC). Variability across folds was assessed by summarizing fold-level metrics with boxplots. After cross-validation, the final trained model was evaluated on the independent 10% holdout test set using the same metrics. In addition to scalar metrics, receiver operating characteristic (ROC) and precision–recall (PR) curves were generated to visualize discriminative performance, and confusion matrices were constructed to characterize error distributions.

Holdout discrimination metrics were computed on the biological-only holdout (12,050 positives and 4,268 natural negatives). ROC-AUC and AUPRC (average precision) are reported as point estimates with percentile 95% confidence intervals from a stratified paired bootstrap (5,000 resamples; positives and negatives resampled separately, with both models scored on the same resampled indices). Pairwise model comparisons used the bootstrap distribution of metric differences (Wald *z* = Δ / SE_Δ_; *P* < 0.001 for both ROC-AUC and AUPRC). Proportion metrics were evaluated with Wilson confidence intervals, and non-AUC pairwise comparisons used two-proportion *z*-tests with Bonferroni correction.

Benchmarking on the SmORFinder dataset. To benchmark MetaMiniProt’s performance, we used the dataset from SmORFinder’s original publication, which contains 138,552 positive and 332,812 negative examples. The dataset was converted to protein sequences for analysis. The model was trained with XGBoost using 300 estimators, a learning rate of 0.05, and a maximum tree depth of 15. A 10-fold cross-validation approach was used to evaluate performance. The model showed near-perfect training performance, achieving 1.000 for accuracy, precision, recall, F1 score, and ROC-AUC. On validation data, the model achieved an accuracy of 0.9843, precision of 0.9791, recall of 0.9672, F1 score of 0.9731, and ROC-AUC of 0.9980. On the same independent holdout set used by SmORFinder, the model achieved an F1 score of 0.770. To remove redundancy and class imbalance, the SmORFinder dataset was curated by removing duplicate sequences and rebalancing the positive and negative classes. The refined dataset included 46,603 negative and 55,388 positive protein sequences, increasing the positive class ratio from 0.294 to 0.543. For this dataset, we trained the model with XGBoost using 100 estimators, a learning rate of 0.05, and a maximum tree depth of 8. A 10-fold cross-validation strategy was similarly employed. Average training metrics included accuracy of 0.9145, precision of 0.8971, recall of 0.9517, F1 score of 0.9236, and ROC-AUC of 0.9789. Validation accuracy was 0.8748, with precision of 0.8584, recall of 0.9216, F1 score of 0.8888, and ROC-AUC of 0.9538.

### Inference

We performed MetaProdigal^26^ with parameters adjusted to include ORFs ≥15 base pairs. We only focused on predicted proteins that were ≤50 amino acids. We used MetaMiniProt to predict small (≤50 amino acid) protein-coding sequences across two large metagenomic datasets: the Human Microbiome Project II (HMP-II) 444K gene catalog and the Global Microbial SmORF Catalog (GMSC). For direct comparisons to SmORFinder, we altered the probability of model-positive to be as stringent. To extend these predictions to phage sequences, PhageMiniProt was applied to all phage genomes in the IMG/VR v4.0 database. Similarly, PhageMiniProt was applied to the early-life gut virome genomes, as well. SmORFinder was already applied to relevant datasets^9,28^. However to reproduce results, we ran SmORFinder with default settings on MG1655 to reproduce the 17 predicted candidates. Additionally, we changed the -idsn1 and -idsn2 flags to 0.0866 to yield exactly 36 model-positive predictions to directly compare to MetaMiniProt.

### Structural confidence analysis

AlphaFold2^54^ was run in single-sequence mode without multiple sequence alignments (MSAs). Predicted local distance difference test (pLDDT) scores were extracted from the resulting models as a measure of structural confidence.

### Homology analysis

Predicted smORFs from PhageMiniProt (2,624,517 sequences) were queried against the deduplicated Fremin gp40K dataset using BLASTp-short^55^, a tailored algorithm for short peptide alignments. Homologous sequences were identified based on an e-value threshold of ≤ 0.05. To ensure robust homology assessment, only alignments with an alignment length between 90% and 110% of the query sequence length were retained.

### MetaRibo Seq read processing

Metagenomic and MetaRibo-Seq^48^ data were downloaded from BioProject: PRJNA510123. Raw MetaRibo-Seq reads were trimmed to remove adapter sequences and low-quality bases using cutadapt^56^. Trimmed reads were aligned to their respective metagenomic assemblies with bowtie^57^. Possible small genes were predicted using modified MetaProdigal^26^, which identifies genes within metagenomic assemblies. Gene annotations included coding sequence coordinates and strand information. The alignment of MetaRibo-Seq reads to possible small genes was quantified using bedtools coverage^58^. For each gene, normalized abundance was calculated as reads per kilobase per million mapped reads (RPKM). Genes with an RPKM > 0.5 were classified as actively translated.

### Metagenomic and metatranscriptomic analyses

Metagenomic and metatranscriptomic sequencing reads^31^ were quality-trimmed using Trim Galore v0.4.0, which internally utilizes Cutadapt v1.8.1, with the parameters --quality 30 and --illumina. Duplicate reads were removed from the metagenomic data using SuperDeduper v1.3.2^59^ with default settings. Quality-filtered metagenomic reads were assembled *de novo* using MEGAHIT v1.2.9^60^ under default parameters. Metatranscriptomic reads were mapped to the corresponding metagenomic assemblies using Bowtie2 v2.5.4^61^. Gene-level expression was quantified using BEDTools coverage^58^, based on the number of reads mapping to each predicted ORF. RPKM values were calculated using custom scripts.

### Expression support for homologous proteins

Homology between PhageMiniProt proteins and possible small proteins predicted in MetaRibo-Seq and metatranscriptomic assemblies were evaluated using BLASTp-short^55^. Query sequences were aligned to a custom database of non-redundant protein sequences using the following criteria: hits with an e-value below 0.05 and an alignment length between 90% and 110% of the query sequence length were retained for further analysis. This allowed us to assess translation of homologs to our model-positive and model-negative PhageMiniProt gene predictions. To evaluate whether predicted model-positive phage candidates were more likely to be transcribed or translated than model-negative candidates, a Two-Proportion Z-Test was employed. Translation proportions for each category were compared, with statistical significance determined using a standard threshold (p < 0.05). This analysis highlighted the higher likelihood of transcription and translation for model-positive phage candidates, supporting their biological relevance.

### Functional annotation

Pfam-A release 30 domains were assigned using hmmscan^53^ (HMMER v3.3.2), retaining hits with full-sequence E-value < 10^−3^. We predicted signal peptides using SignalP-6.0^33^ using default parameters (--organism other). We predicted which proteins were transmembrane using TMHMM^34^. We determined which viruses were temperate or virulent using PhaTYP^62^ with default settings. Proteins were assessed for antimicrobial properties using Macrel^36^ using default settings (which also includes hemolytic prediction). Proteins with signal peptides cleaved were assessed for antimicrobial properties using AmPEP^63^ using default settings.

Antimicrobial peptides were aligned using MAFFT^64^ (v7.525) with parameters optimized for speed on large datasets: --retree 1, --maxiterate 0, --nofft, and --parttree. This produced a global multiple sequence alignment. A phylogenetic tree was constructed from the alignment using FastTreeMP^65^ (v2.1.11 SSE3) with the parameters -fastest, -nome, -noml, and -nosupport. The tree was visualized using the Iroki web server^66^.

### Small protein clustering

A total of 2,624,517 small proteins were clustered using CD-HIT^49^ (v4.8.1) with the following parameters: -n 2, -p 1, -c 0.5, -d 200, -M 50000, -l 5, -s 0.95, -aL 0.95, and -g 1. These settings allowed for clustering sequences at a 50% sequence identity threshold, generating 1,486,719 clusters. The representative sequence from each cluster was used for subsequent analyses. This method was identically applied to the early-life gut virome data. FoldSeek^67^ (Release 10-941cd33) easy-search using prostt5-mode was performed to determine which structures are similar to PDB (e value < 0.001).

### Mature peptide clustering

On proteins with signal peptides cleaved, we created peptide clusters using MMseqs2^68^ with relaxed thresholds (parameters: --min-seq-id 0.3 -c 0.5 --cov-mode 1 --cluster-mode 2 -e 0.001).

### Entericidin genomic neighborhoods

To assign hosts to phage encoding entericidins, we used iPhoP^69^ with default settings. We conducted a genomic neighborhood analysis by annotating Pfam domains within 2 kb of all proteins in our database that contained signal peptides and quantified their co-occurrence with entericidin proteins. geNomad and CheckV metrics on the viruses were already precomputed with IMGVR 4.0.

### Population analysis of entericidin loci

To test whether the genomic features of entericidin loci generalize across phage diversity, we performed a matched case–control analysis within IMG/VR v4. Of 659,059 high-confidence viral contigs with predicted lifestyle calls (449,998 virulent, 209,061 temperate; 24,691,316 proteins), 203 entericidin-positive contigs (191 virulent, 12 temperate) were retained as cases. Each case was matched to five controls (n = 1,015) from the same lifestyle stratum, exactly on predicted quality, topology, and host class, and within calipers on contig length (±10%), CDS count (±20%), completion (±10 percentage points), and geNomad score (±0.05); each control was used only once. Proteins were screened at model-specific gathering (GA) thresholds against three model sets: (i) a 740-model phage-hallmark panel (263 curated models covering lysis, integration, replication, and regulation, plus 477 models derived from geNomad v1.9 VIRUS_HALLMARK markers) against all 24.69 million proteins (3,003,309 hits), yielding per-contig feature vectors; (ii) full Pfam-A (30,134 models) against the 90,143 proteins encoded on case and control contigs for unbiased discovery; and (iii) a reduced 46-domain panel against the full population to estimate genome-wide background presence. Domain associations were tested by Fisher’s exact test within lifestyle strata with Benjamini–Hochberg correction (q < 0.05) and by logistic regression adjusted for completion, geNomad score, log-transformed length, and CDS count. The hallmark-panel search used pyhmmer v0.12.3 (**Supplementary Data 7**).

### Intracellular toxicity assays

Candidate peptides were codon-optimized for expression in E. coli (IDT Codon Optimization Tool), synthesized as BsaI-flanked DNA fragments (Twist Bioscience), and assembled into pRW001-sc101-Kan-pJEx by Golden Gate assembly. Constructs were transformed into E. coli K-12 MG1655 and maintained on LB supplemented with kanamycin (50 μg/mL). Empty pRW001 served as the negative control; the human cathelicidin LL-37 and native entericidin B (EcnB) served as positive toxicity controls. Transformed strains were grown overnight in LB-kanamycin (50 μg/mL) at 37°C, 250 rpm. Subcultures were grown to OD_600_ ≈ 0.4, normalized to OD_600_ = 0.4, serially diluted 10-fold to 10^-6^, and 5 μL of each dilution was spotted onto LB-kanamycin agar with or without crystal violet (150 nM) to induce pJEx-driven peptide expression. Plates were incubated 16-18 h at 37°C, and toxicity was scored by comparing colony size and dilution endpoints between induced and uninduced conditions. AMP and entericidin toxicity assays were each performed in three independent biological experiments (n = 3). Additional paired-plate comparisons used cultures standardized to OD_600_ = 0.4 and plates containing 0 or 150 nM crystal violet (**Extended Data Fig. 8**). Complete embedded photographs and panel provenance are provided in Supplementary Data 9.

### Statistical analysis

Fisher’s Exact test was used to test if RNAcode support was enriched among MetaMiniProt model-positive candidates relative to background. Pairwise comparisons between MetaMiniProt and SmORFinder were performed using two-sided Student’s t-tests and Mann–Whitney U tests to assess differences in distributions. Cohen’s d was calculated as an effect size measure. A Two-Proportion Z-Test was used to identify enrichment in translation in model-positive vs model-negative PhageMiniProt predictions. Enrichment tests were performed at the sequence level; effect sizes (Cohen’s h/d) are emphasized because p-values are sensitive to large n.

Pfam domain enrichment by lifestyle and ecosystem. The association between PFAM domains and phage lifestyle (virulent or temperate) and human ecosystem was evaluated using Fisher’s exact test. Statistical significance was assessed by filtering the data based on a Benjamini–Hochberg FDR-corrected p-value threshold of 0.05. In addition, PFAM domains with an Odds Ratio greater than 2 or less than 0.5 were selected for visualization, as these represent the most significantly enriched or depleted associations. For visualization, the Odds Ratios of PFAM domains enriched in virulent phages were log-transformed (log(Odds Ratio)), while for domains enriched in temperate phages with an Odds Ratio less than 1, the inverse of the Odds Ratio (1/Odds Ratio) was applied. The same approach was applied to Human vs Non-Human ecosystems.

### Visualization

For rarefaction analysis, we randomly sampled projects from the dataset, 250 projects at a time. For each sampled project, we counted how many unique proteins from each ecosystem were newly discovered based on the proteins associated with the sampled project. At each iteration, we calculated the cumulative number of unique proteins for each ecosystem by adding the proteins found in the sampled project to the previously identified proteins. This process was repeated for 10 iterations to account for variability in the sampling process. The cumulative number of unique proteins found for each ecosystem was plotted against the number of projects sampled, with the x-axis representing the cumulative number of sampled projects and the y-axis representing the cumulative number of unique proteins discovered.

For ribbon diagrams, each small protein was represented as a virus phylum and host phylum pair. Missing values were replaced with NA. Rare taxa (those with fewer than 1000 occurrences) were grouped into an “Other” category for both virus and host phyla. Each virus-host interaction was represented by a ribbon and assigned a random color. Due to the high proportion of viruses with “NA” as their host, we did not vary ribbon thickness with connection frequency. For UpSet plots, we plotted the interactions of ecosystem, lifestyle, virus taxonomy, and host taxonomy for clusters of small genes with at least 10 members.

### Early life virome analysis

For longitudinal analyses, protein cluster richness over the first 500 days of life was assessed using a dataset of microbiome samples with known birth modes (cesarean section [CS] vs. vaginal). Samples were filtered to include only those with days of life (DOL) ≤ 500. Protein cluster richness was calculated as the number of unique protein clusters per sample. For visualization, DOL was binned into 50-day intervals, and the mean protein cluster richness across all birth modes was plotted as points. To assess the effect of age and birth mode on protein richness, we fit a linear mixed-effects model (LMM), with protein cluster richness per sample as the dependent variable, days of life, birth mode, and their interaction as fixed effects, and study as a random effect to account for study-level variability. Early-life proteins were compared with the phage AMP and entericidin sets after removal of the initial methionine, which Macrel omits from its output. Homology was assessed by global alignment (BLOSUM62, gap open −11, gap extend −1) using the clustering criteria above, and entericidin domains by hmmsearch (HMMER 3.3) against Pfam PF08085.

Key experimental and computational resources are listed in **Supplementary Table 1.**

## Data availability

Supplementary Data 1–8 are available at https://zenodo.org/records/24432088 (DOI: 10.5281/zenodo.24432088). These include prediction sequences, metadata, functional annotations and the AMP, entericidin and early-life virome analyses. Additional information needed to reanalyze the data is available from the corresponding author upon request. Source photographs and panel provenance for the additional AMP and entericidin assays are supplied separately as Supplementary Data 9.

Plasmids generated in this study (pRW001-sc101-Kan-pJEx carrying each candidate peptide, LL-37, and EcnB) are available from the corresponding author on request and will be deposited at Addgene.

## Code availability

PhageMiniProt v0.3.0, the bundled PhageMiniProt and MetaMiniProt classifiers, and a utility for training additional ESM-2-based classifiers are available at https://github.com/bfremin-igi/PhageMiniProt. Benchmark sequence partitions, the cluster-to-split mapping and the trained PhageMiniProt model are archived in finalmodel.tar.gz at https://doi.org/10.5281/zenodo.23019368. The optional training command uses a stratified random holdout and differs from the cluster-aware 90:10 split used for the published PhageMiniProt benchmark. A web interface for small-scale use is available at https://huggingface.co/spaces/bfremin/MiniProt.

## Acknowledgements

CR acknowledges funding support in part from Lyda Hill Philanthropies, Acton Family Giving, the Valhalla Foundation, Hastings/Quillin Fund - an advised fund of the Silicon Valley Community Foundation, the CH Foundation, Laura and Gary Lauder and Family, the Sea Grape Foundation, the Emerson Collective, Mike Schroepfer and Erin Hoffman Family Fund - an advised fund of Silicon Valley Community Foundation, the Anne Wojcicki Foundation through The Audacious Project at the Innovative Genomics Institute; the Food Allergy Fund and Sandia National Lab.

## Author contributions

Conceptualization: B.J.F. and C.R. Methodology: B.J.F. performed the computational work; R.S.W. and N.I.G. performed the bench work for AMPs and Entericidins toxicity assays. B.J.F. and C.R. wrote the manuscript with input from all authors.

## Supplementary Information

**Supplementary Table 1** lists the key resources used in the study. Supplementary Data 1–8 are available in the linked Zenodo deposit.

**Supplementary Data 1:** Protein sequences of PhageMiniProt predictions in FASTA format (*.faa*).

**Supplementary Data 2:** Comprehensive metadata for all PhageMiniProt predictions, including taxonomic, functional, and ecological annotations.

**Supplementary Data 3:** Protein sequences of HMP-II MetaMiniProt predictions in FASTA format (*.faa*). List of GMSC MetaMiniProt predictions.

**Supplementary Data 4:** Signal peptide prediction results for PhageMiniProt-identified proteins.

**Supplementary Data 5:** Pfam domain enrichment analysis by lifestyle and ecosystem as well as Foldseek results.

**Supplementary Data 6:** Antimicrobial peptide (AMP) prediction results, including novel AMP annotations.

**Supplementary Data 7**: Entericidin analyses, including host prediction and AmPEP results.

**Supplementary Data 8**: Early-life phage small proteins, cluster results, and associated metadata.

**Supplementary Data 9:** Complete embedded photographs, panel crops and provenance for the additional AMP and entericidin growth assays shown in **Extended Data Fig. 8.**

