## Supplementary figures and images for "Protein language model classification of microbial and viral small proteins uncovers phage antimicrobial peptides and entericidins"

### ED8a.png

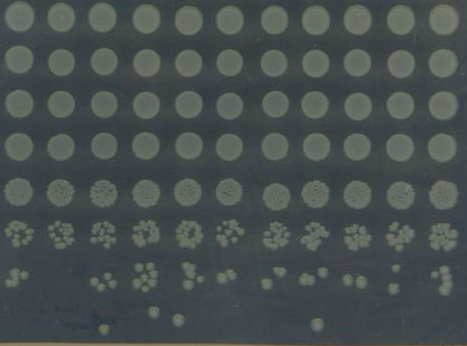

### ED8b.png

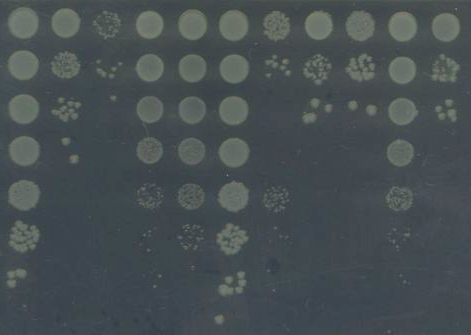

### ED8c.png

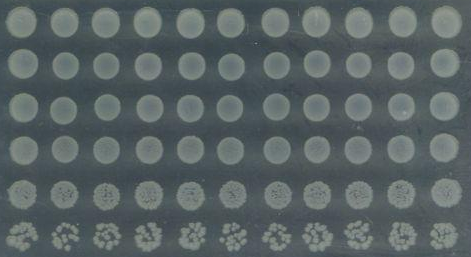

### ED8d.png

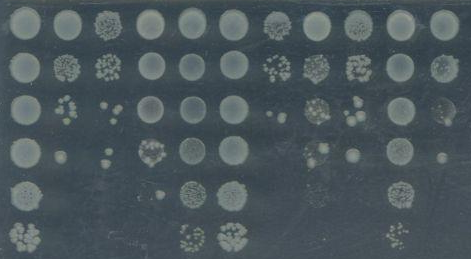

### ED8e.png

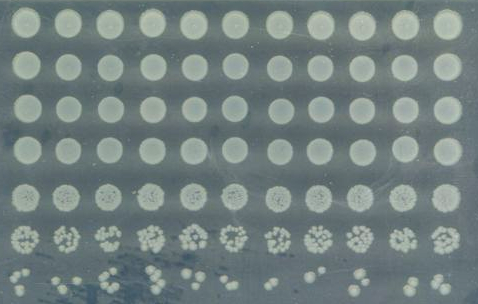

### ED8f.png

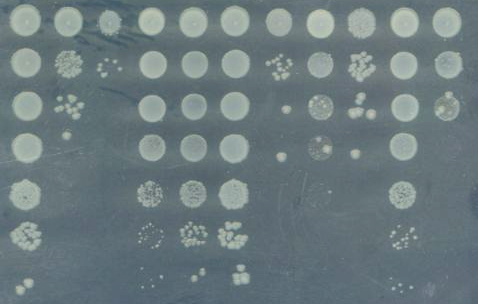

### Extended_Data_Fig_8.pdf

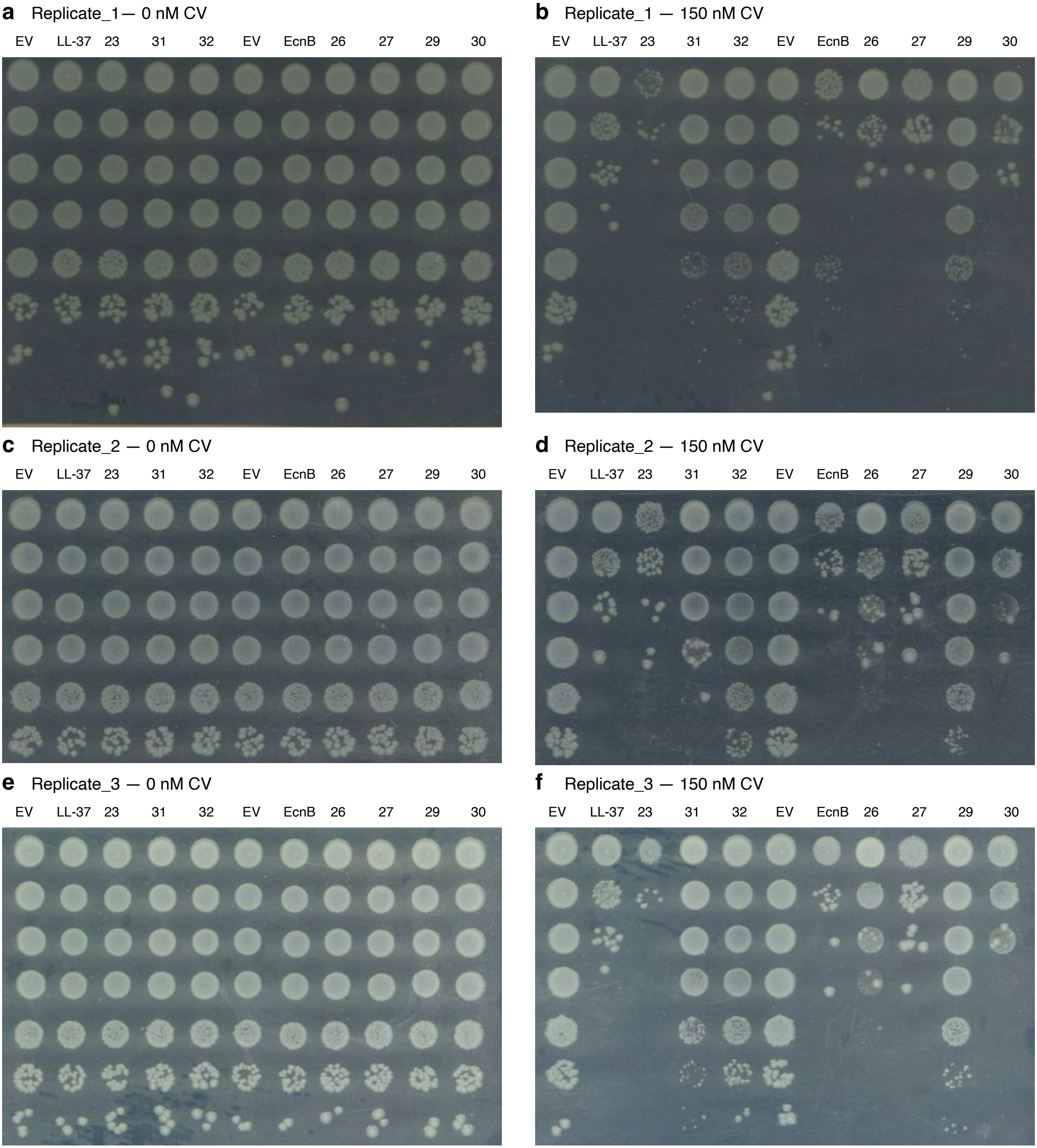

a Replicate_1— 0 nM CV
EV LL-37 23 31 32 EV EcnB 26 27 29 30
b Replicate_1 — 150 nM CV
EV LL-37 23 31 32 EV EcnB 26 27 29 30
c Replicate_2 — 0 nM CV
EV LL-37 23 31 32 EV EcnB 26 27 29 30
d Replicate_2 — 150 nM CV
EV LL-37 23 31 32 EV EcnB 26 27 29 30
e Replicate_3 — 0 nM CV
EV LL-37 23 31 32 EV EcnB 26 27 29 30
f Replicate_3 — 150 nM CV
EV LL-37 23 31 32 EV EcnB 26 27 29 30

### Extended_Data_Fig_8.png

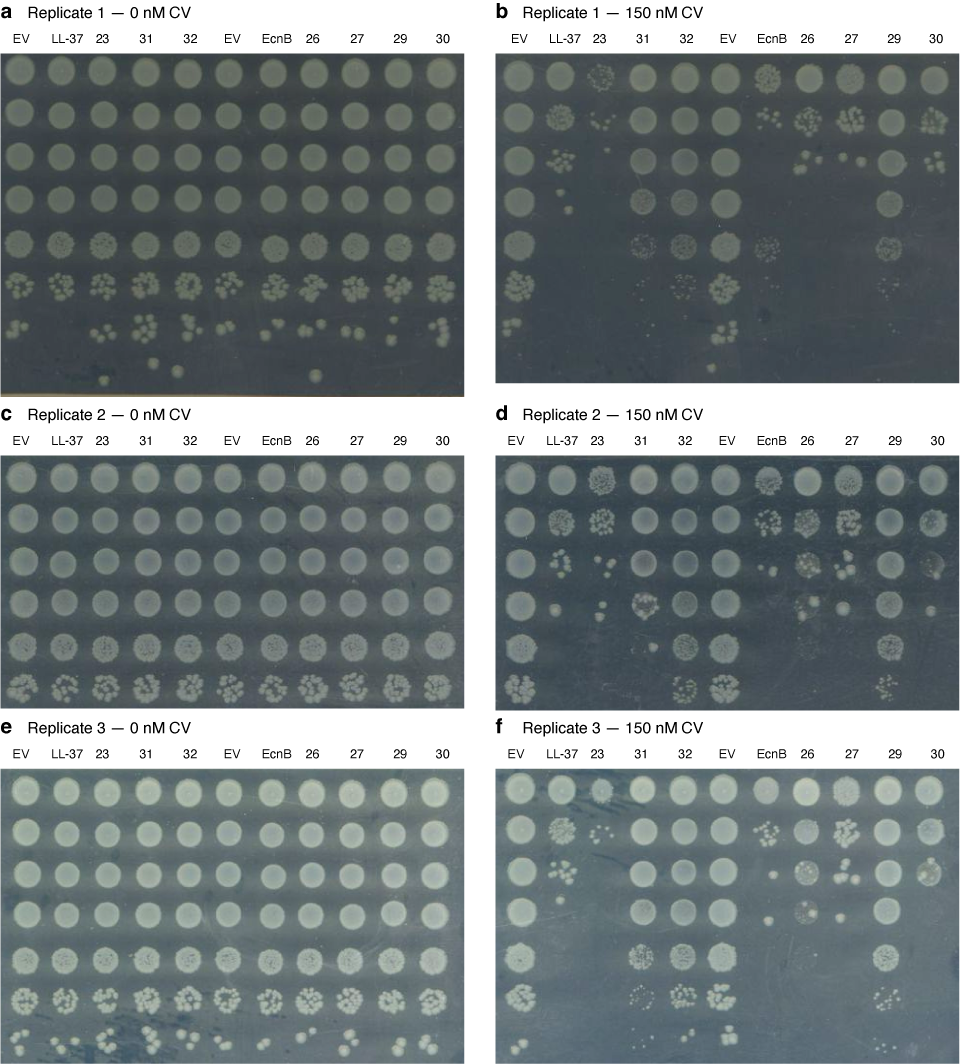

### Extended_Data_Figure_1.png

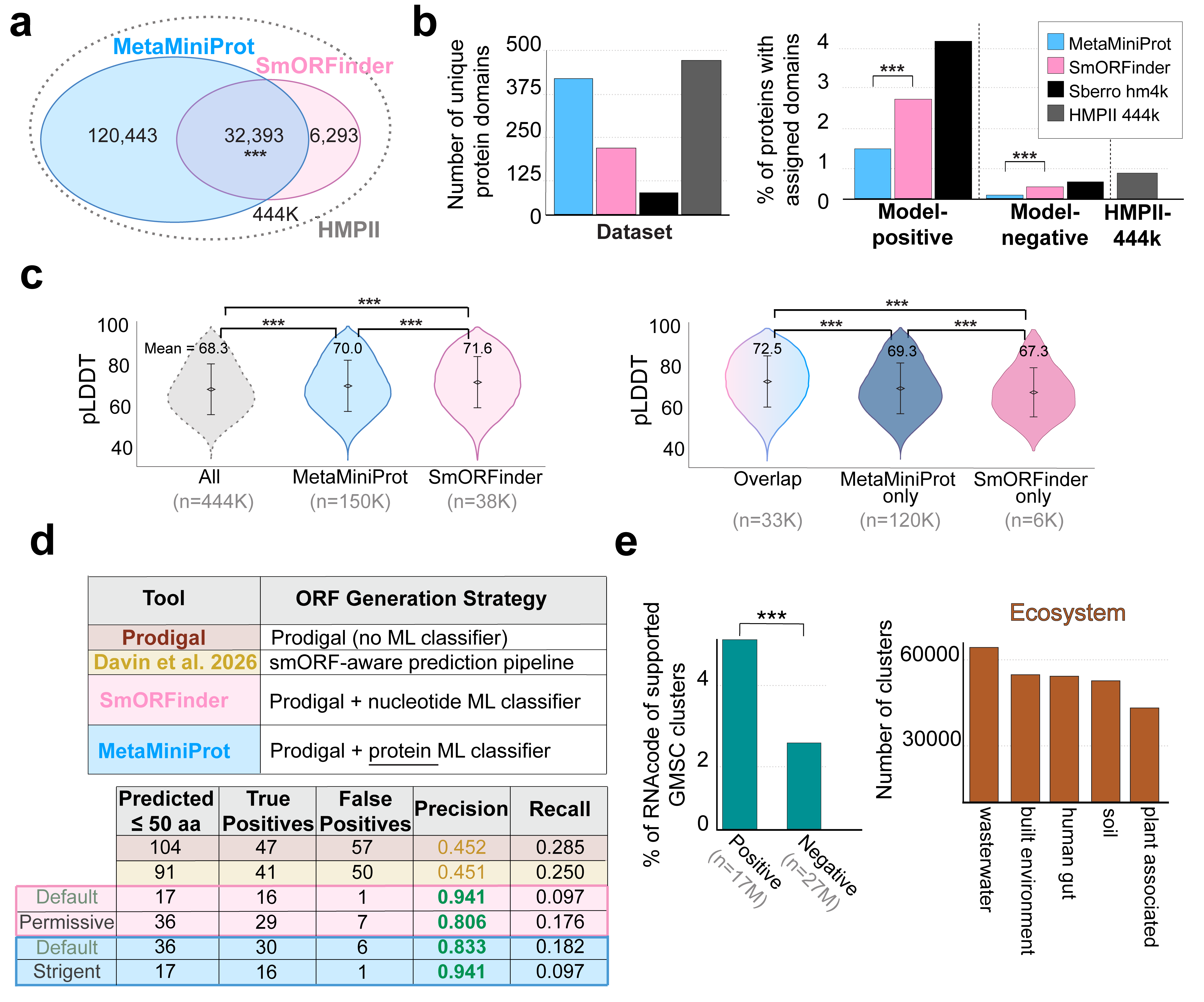

### Extended_Data_Figure_2.png

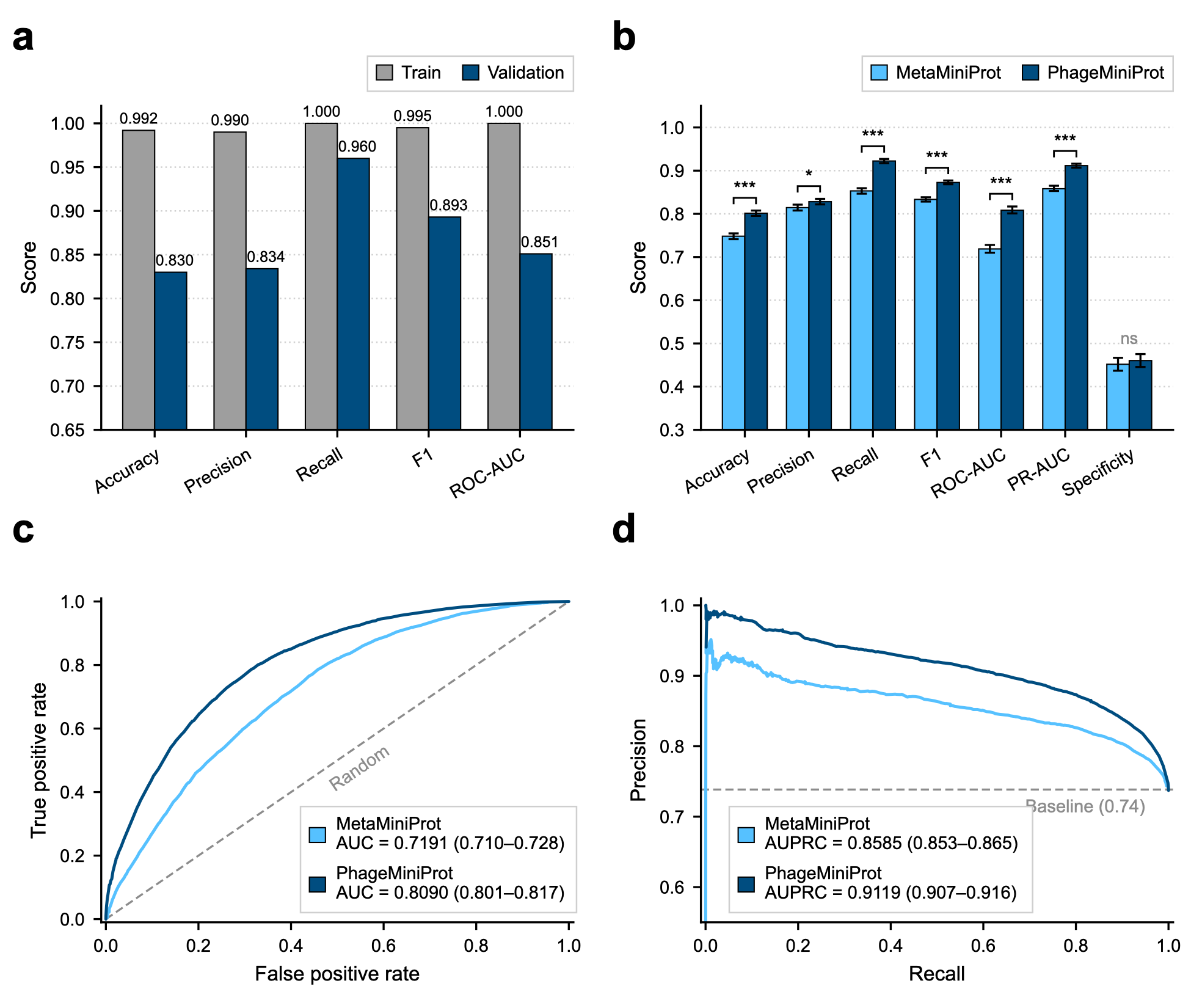

### Extended_Data_Figure_3.png

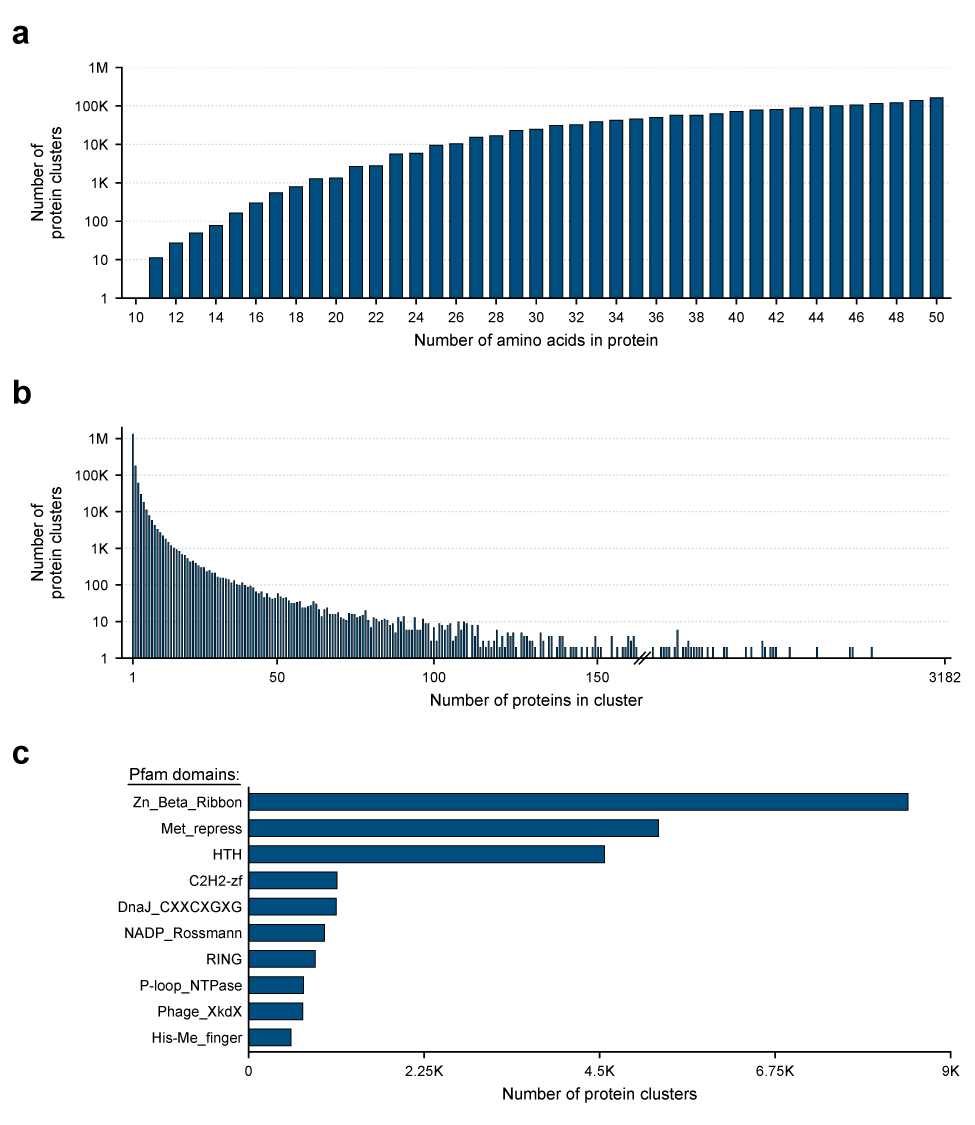

### Extended_Data_Figure_4.png

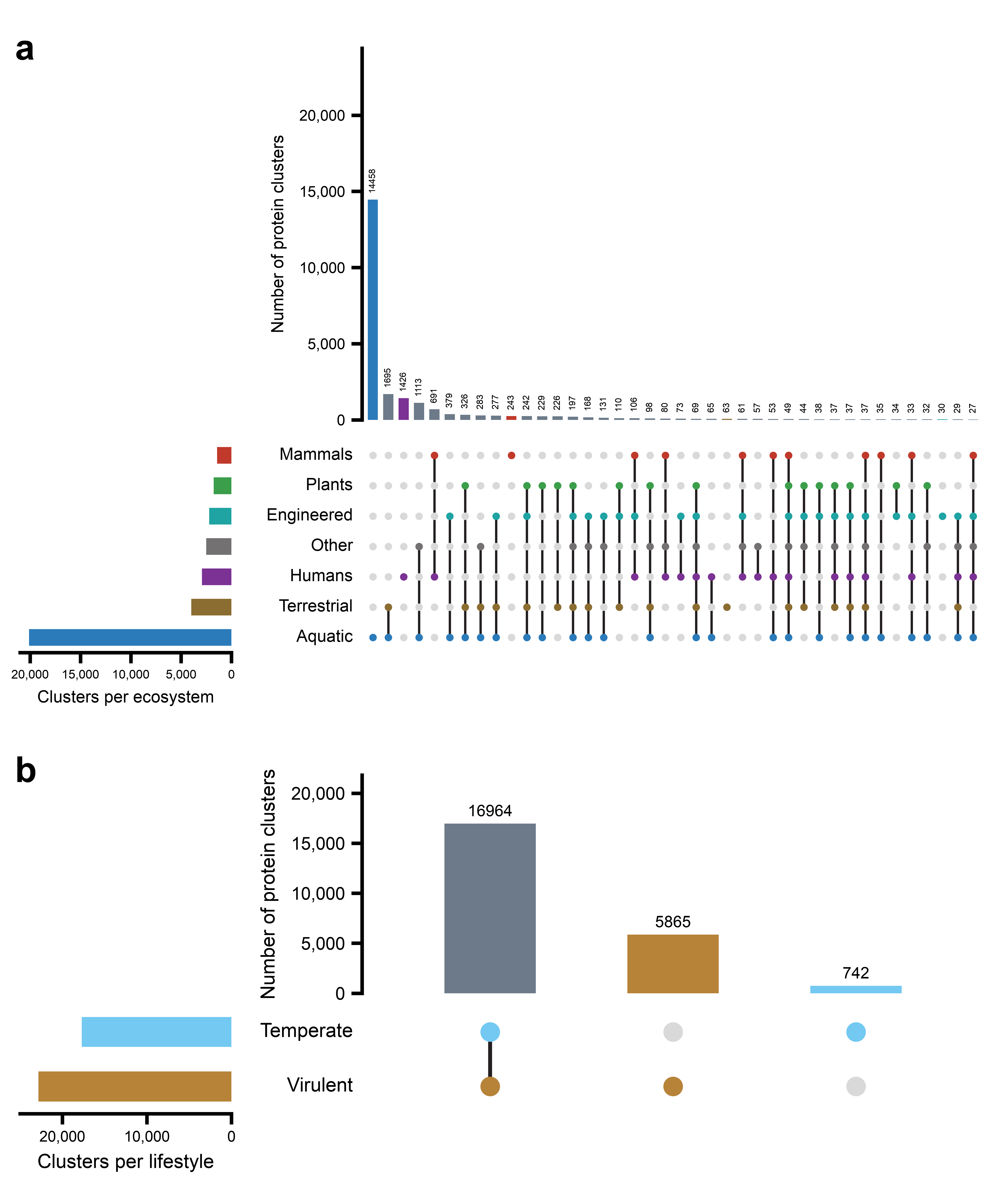

### Extended_Data_Figure_5.png

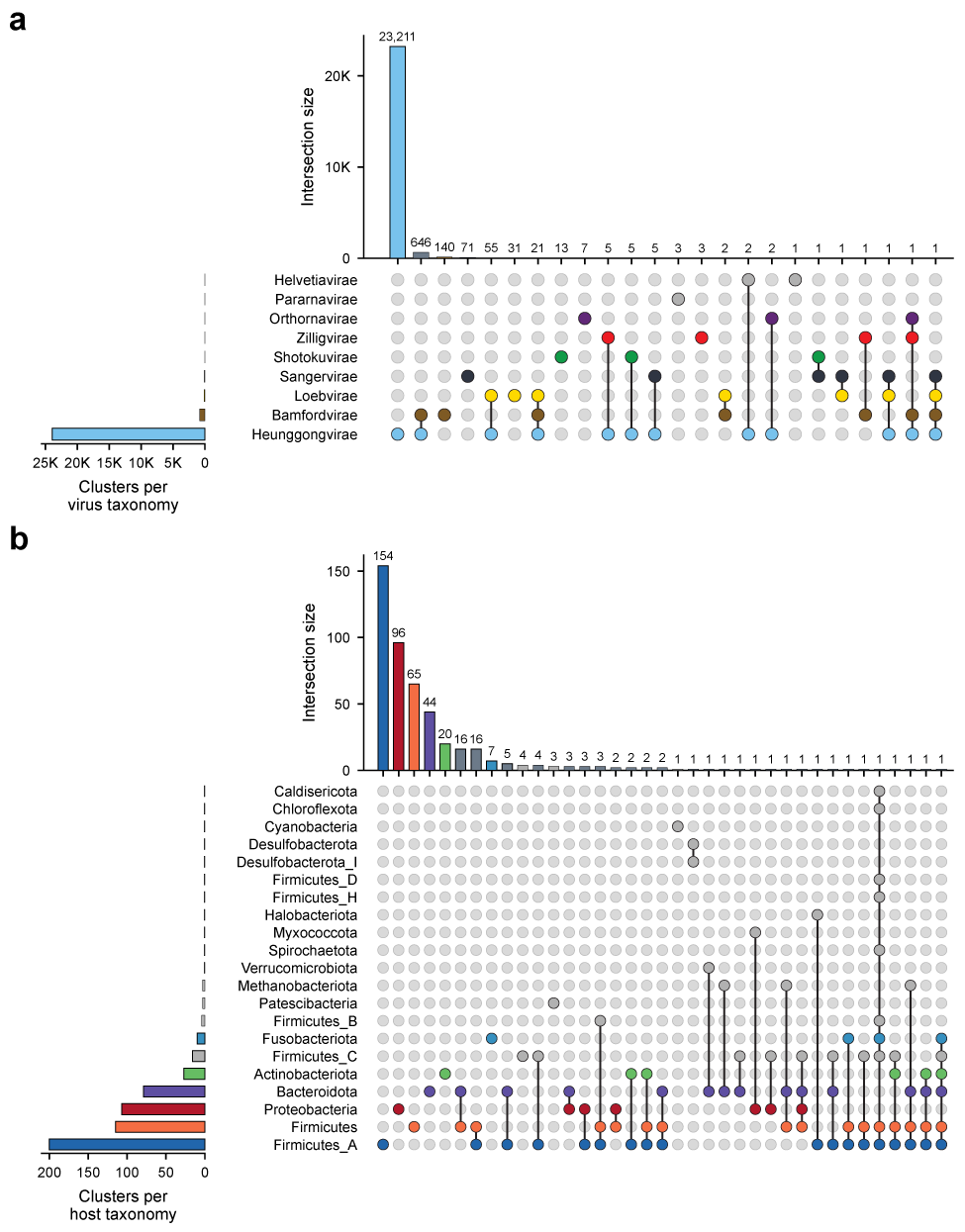

### Extended_Data_Figure_6.png

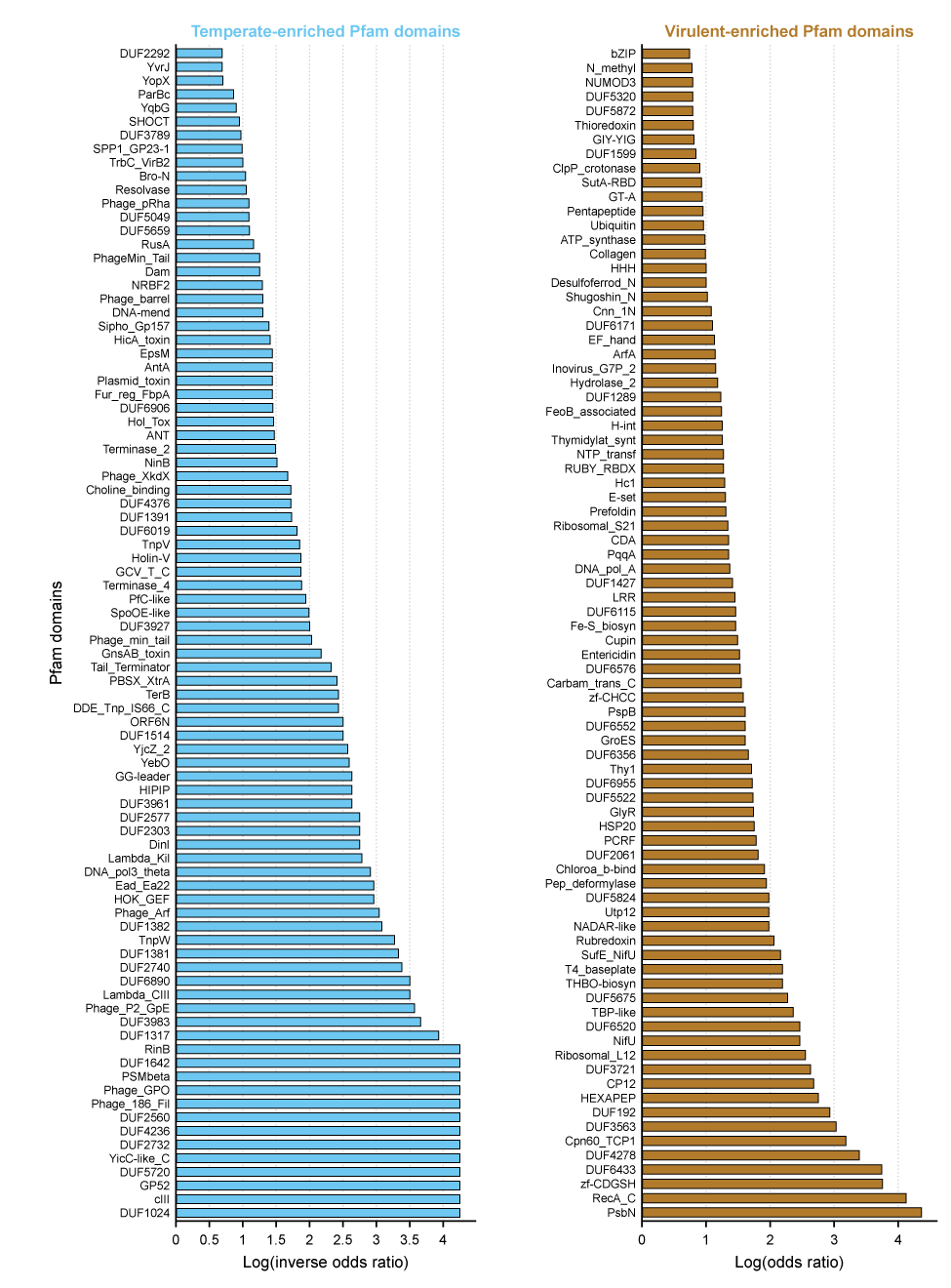

### Extended_Data_Figure_7.png

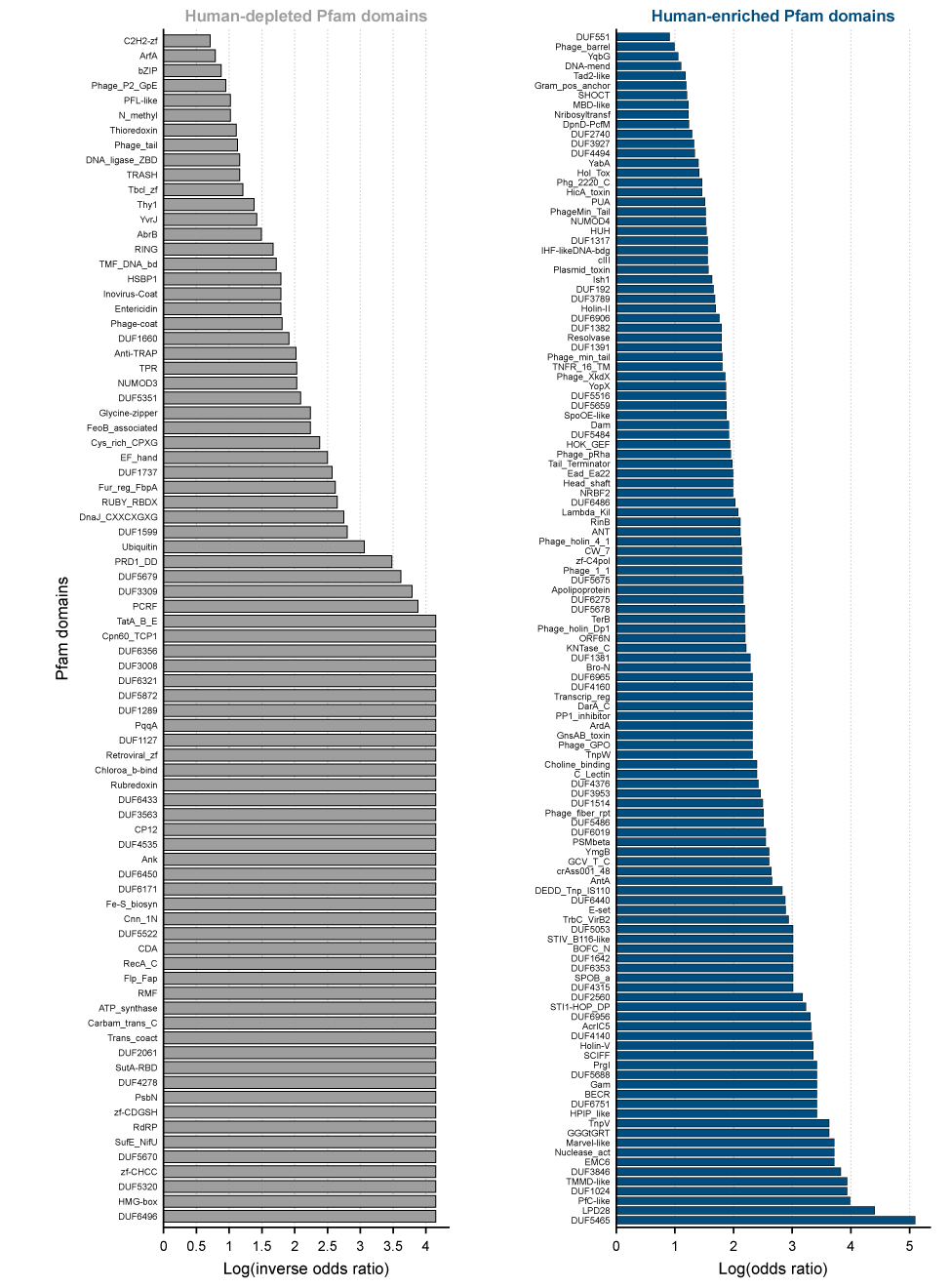

### image78.jpg

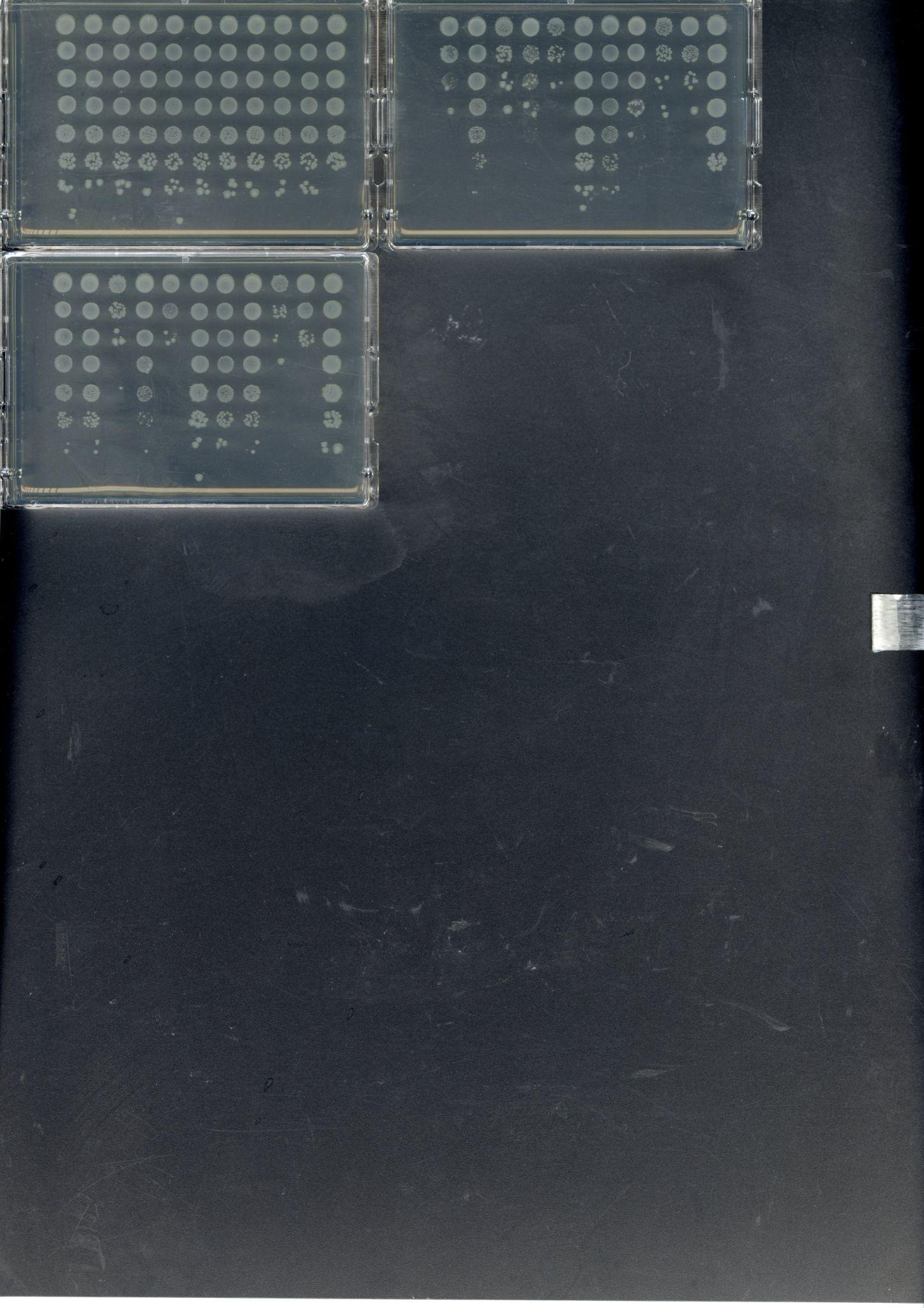

### image80.png

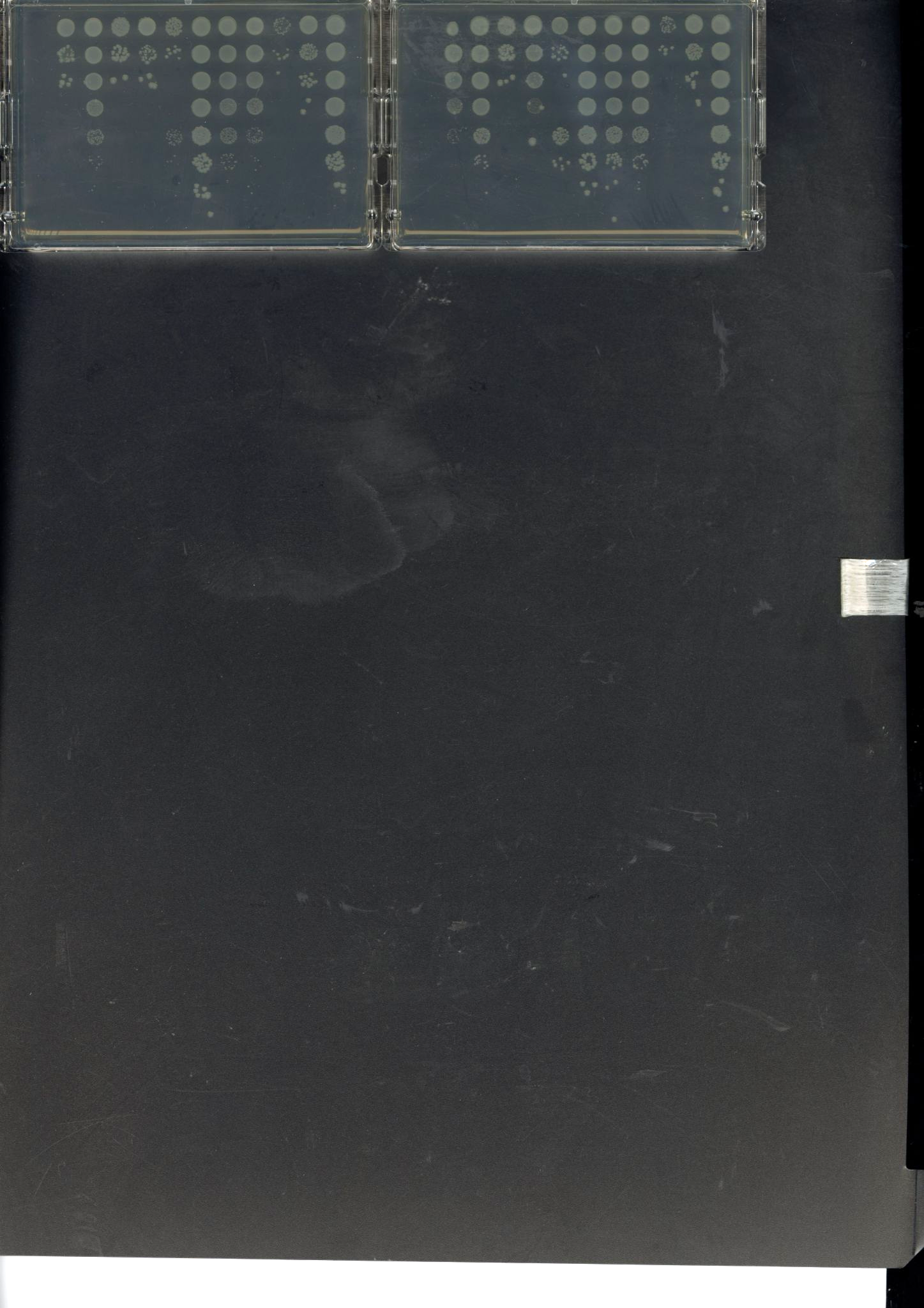

### image82.png

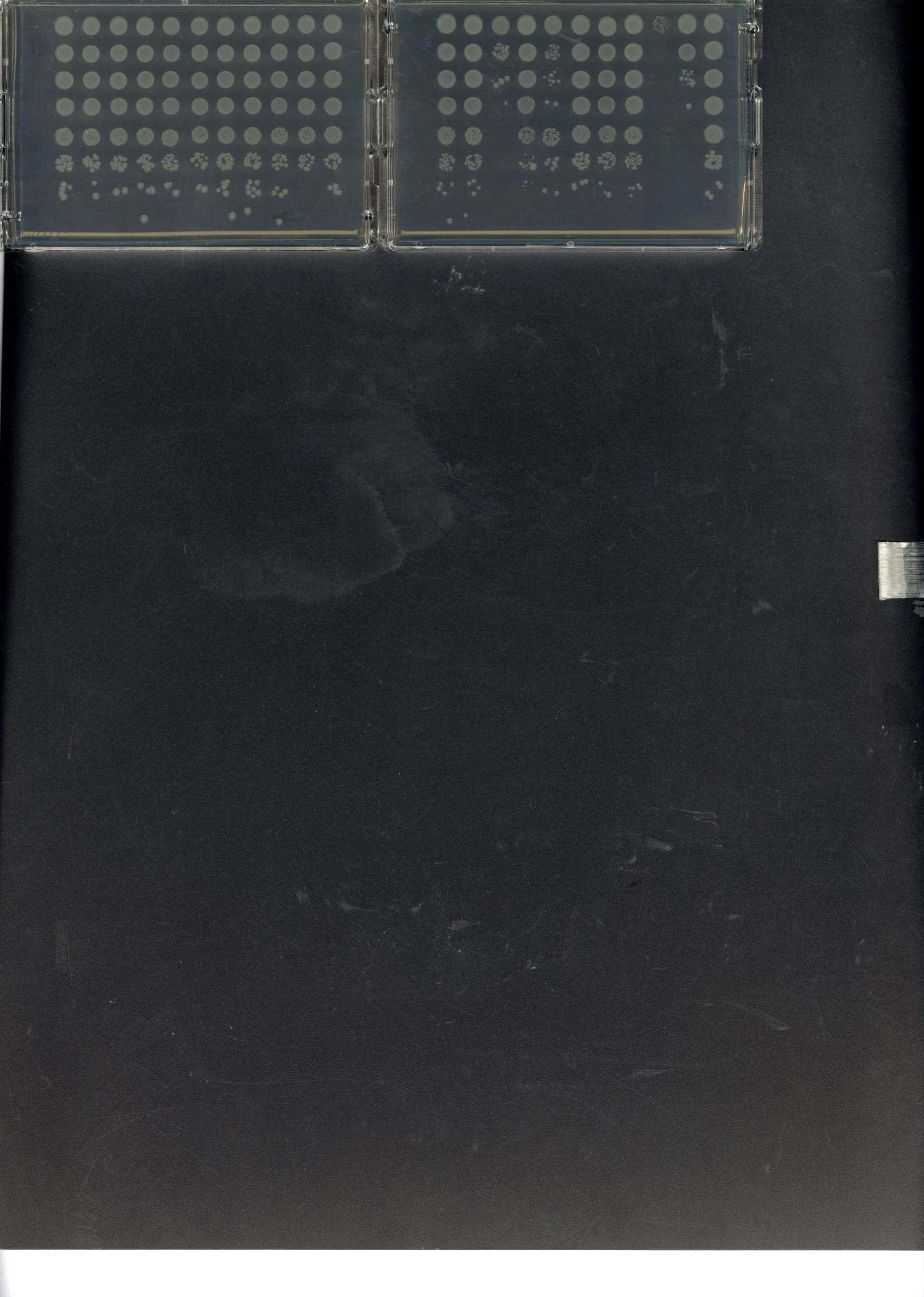

### image83.png

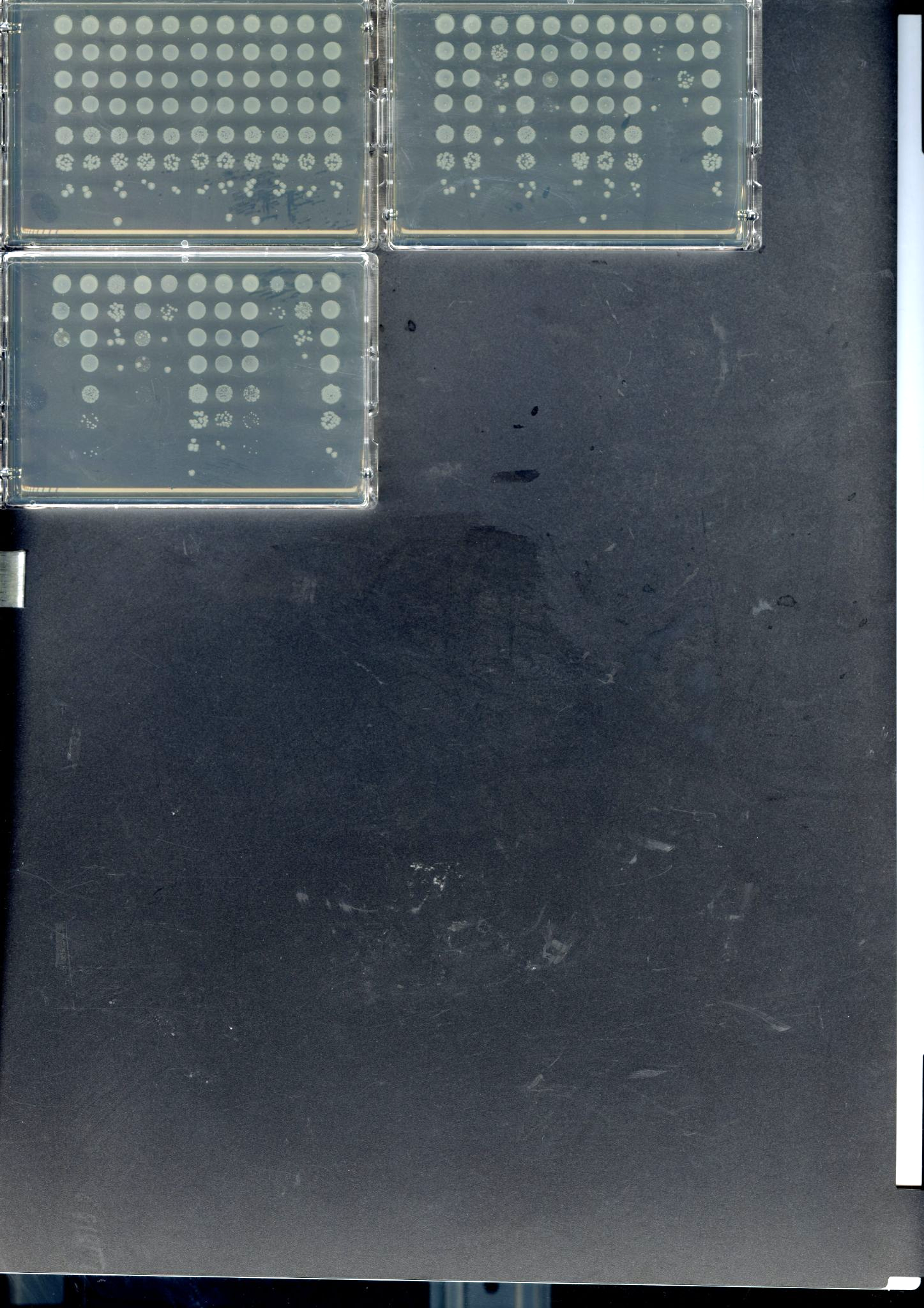
