## Supplementary_Data 1-9 for "Protein language model classification of microbial and viral small proteins uncovers phage antimicrobial peptides and entericidins": README.txt

SUPPLEMENTARY DATA 1-9

1: PhageMiniProt-positive protein sequences (FASTA, gzip compressed).
2: PhageMiniProt predictions and metadata (original text table, gzip compressed).
3: HMP-II MetaMiniProt sequences and GMSC predictions.
4: Signal-peptide predictions and processed sequences.
5: Pfam domain enrichment and Foldseek results.
6: AMP prediction results and tested AMP sequences.
7: Entericidin predictions, tested-peptide key and population analysis.
8: Early-life virome protein sequences, clusters and sample metadata.
9: Additional paired AMP/entericidin growth assays, source photographs, exact crops and panel provenance.


Study data record: https://zenodo.org/records/24432088
Separate benchmark/model archive: https://zenodo.org/records/23019368
