## Extended_Data for "Protein language model classification of microbial and viral small proteins uncovers phage antimicrobial peptides and entericidins"

*Correspondence: cronda@berkeley.edu


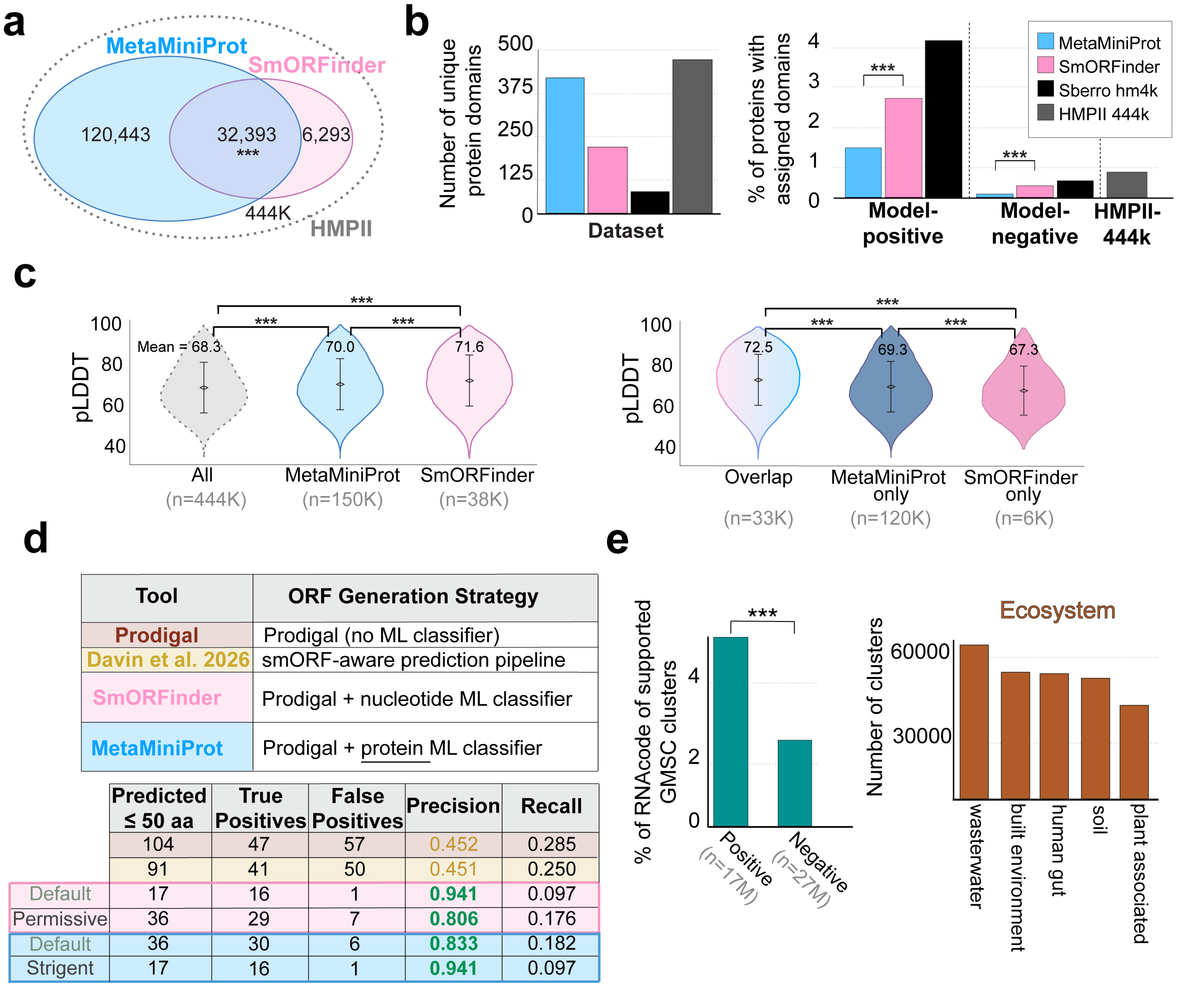


| Tool | ORF Generation Strategy |
| --- | --- |
| **Prodigal** | Prodigal (no ML classifier) |
| **Davin et al. 2026** | smORF-aware prediction pipeline |
| **SmORFinder** | Prodigal + nucleotide ML classifier |
| **MetaMiniProt** | Prodigal + protein ML classifier |

| | Predicted ≤ 50 aa | True Positives | False Positives | Precision | Recall |
| --- | --- | --- | --- | --- | --- |
| | 104 | 47 | 57 | 0.452 | 0.285 |
| | 91 | 41 | 50 | 0.451 | 0.250 |
| Default | 17 | 16 | 1 | **0.941** | 0.097 |
| Permissive | 36 | 29 | 7 | **0.806** | 0.176 |
| Default | 36 | 30 | 6 | **0.833** | 0.182 |
| Strigent | 17 | 16 | 1 | **0.941** | 0.097 |

**Extended Data Figure 1. MetaMiniProt benchmarking against SmORFinder. a.** Prediction overlap across approximately 444,000 HMP-II protein clusters. **b.** Numbers of unique domain assignments and fractions of proteins with assigned domains at the plotted default thresholds; matched-stringency comparisons are reported in the main text. **c.** AlphaFold pLDDT distributions for all candidates, model-positive candidates and tool-specific subsets. pLDDT measures predicted structural confidence and does not establish coding status. **d.** Predictions compared with 164 EcoCyc-validated small proteins from *E. coli* K-12 MG1655. “False positives” denote predictions absent from this curated reference set, rather than experimentally established noncoding sequences. Recall depends on upstream ORF calling; seven reference proteins were identical to training sequences. **e.** RNAcode support among model-positive and model-negative GMSC clusters, and the five most represented ecosystems among model-positive clusters.

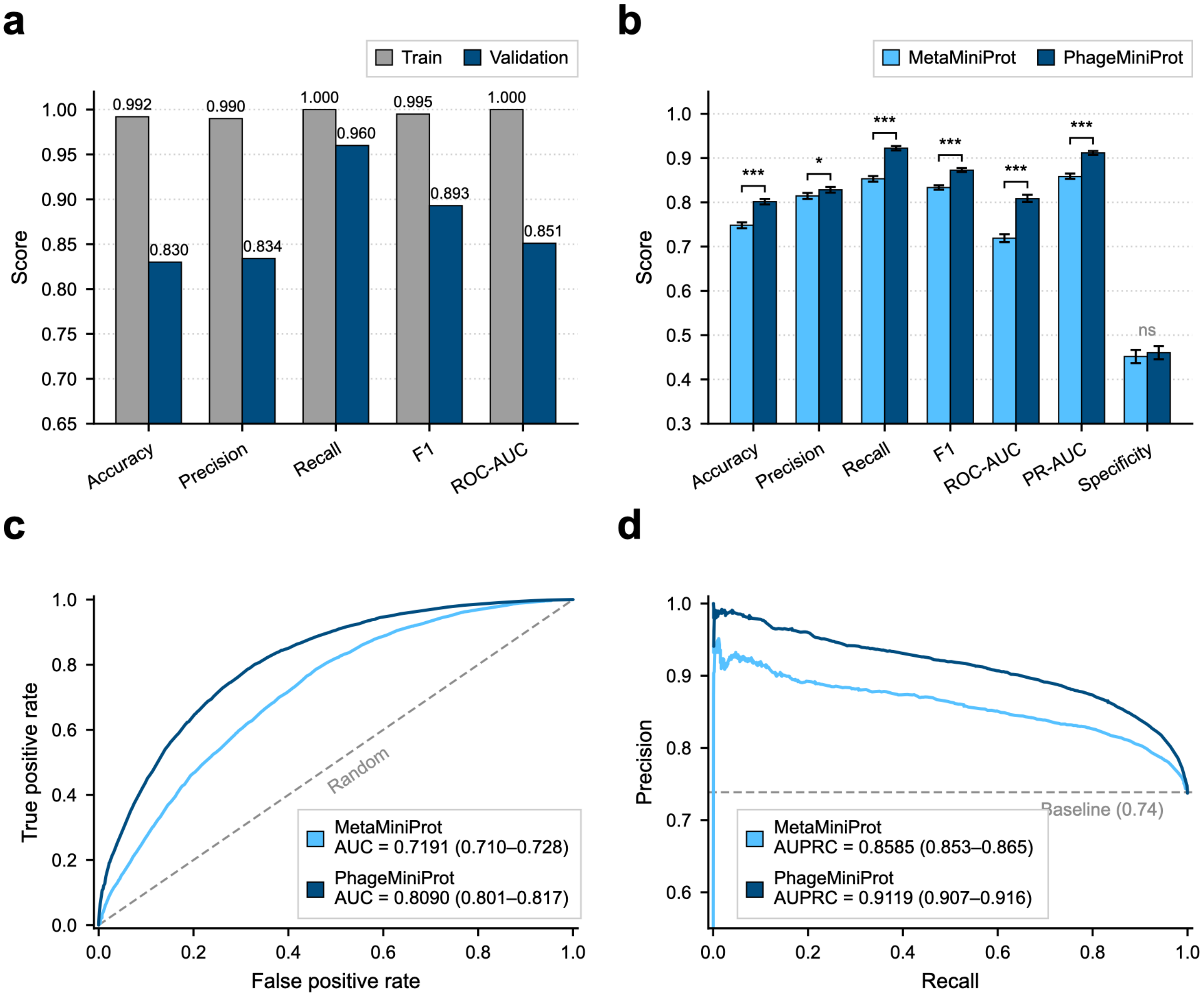


**Extended Data Figure 2. PhageMiniProt benchmark performance.** **a.** Training versus validation metrics across 10-fold cross-validation of PhageMiniProt. **b.** Holdout comparison of MetaMiniProt versus PhageMiniProt on 16,318 biological-only sequences (12,050 positive and 4,268 natural negative sequences; 73.8% positive). Error bars indicate 95% confidence intervals (Wilson score intervals for Accuracy, Precision, Recall and Specificity; delta-method intervals for F1; 5,000-resample stratified paired bootstrap percentile intervals for ROC-AUC and PR-AUC). Brackets indicate Bonferroni-adjusted two-sided significance across 7 comparisons (two-proportion z-tests for proportion metrics, Wald test for F1 and stratified paired bootstrap Wald tests for ROC-AUC and PR-AUC; * $P_{adj} < 0.05$, *** $P_{adj} < 0.001$; ns, not significant, $P = 0.42$). **c.** ROC curves. PhageMiniProt ROC-AUC was 0.8090 (95% CI, 0.801–0.817), compared with 0.7191 (95% CI, 0.710–0.728) for MetaMiniProt ($\Delta = 0.090$, $P < 0.001$). **d.** Precision–recall curves. PhageMiniProt AUPRC (average precision) was 0.9119 (95% CI, 0.907–0.916), compared with 0.8585 (95% CI, 0.853–0.865) for MetaMiniProt ($\Delta = 0.053$, $P < 0.001$). Confidence intervals and pairwise $P$ values in c and d were computed by stratified paired bootstrap (5,000 resamples). The horizontal baseline reflects the positive-class fraction (0.74).

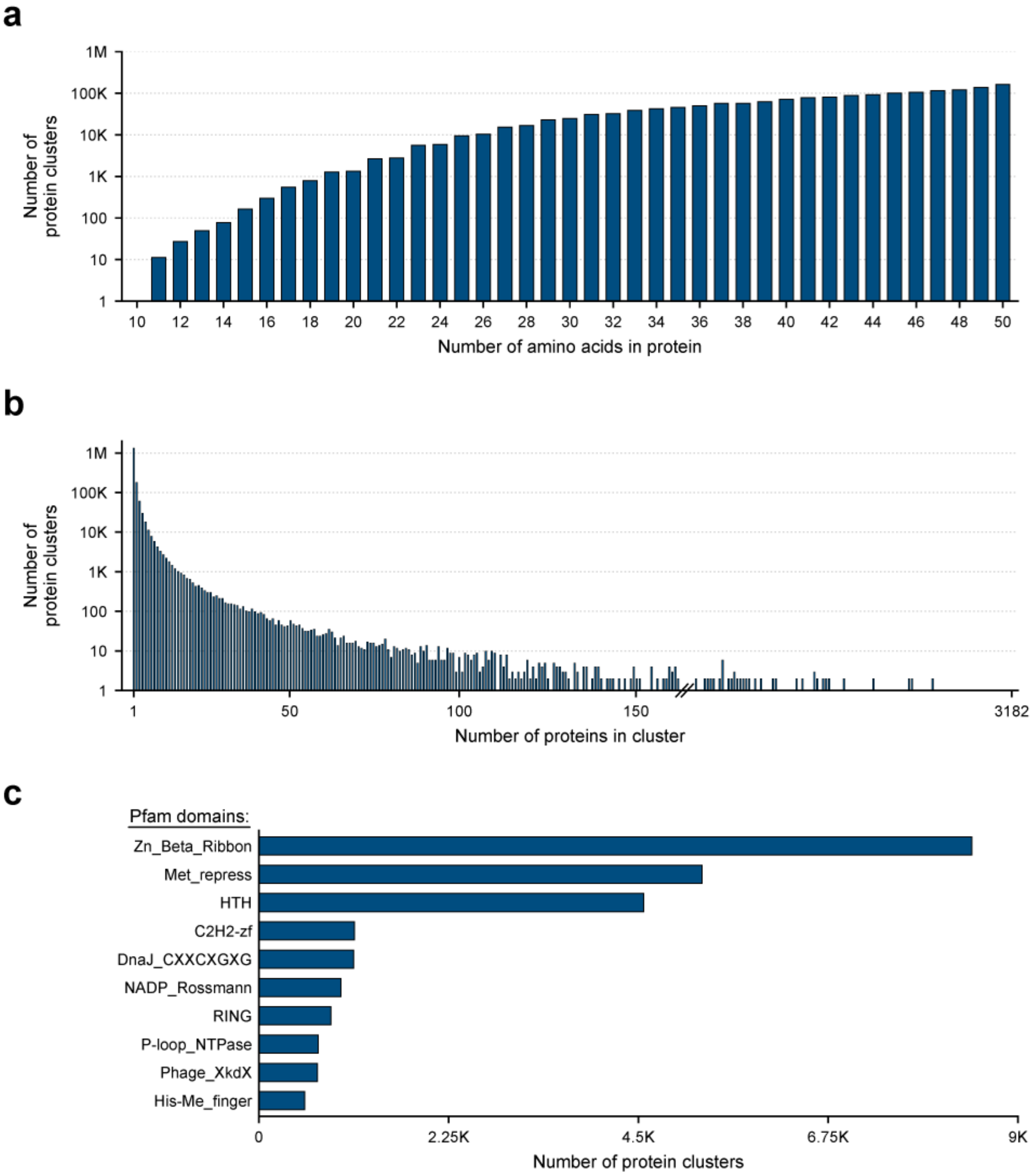


**Extended Data Figure 3. Clustering and functional annotation of small-protein candidates. a.** Numbers of protein clusters by representative protein length, from 10 to 50 amino acids. **b.** Distribution of cluster sizes. **c.** The ten most frequent Pfam domains assigned to protein clusters.

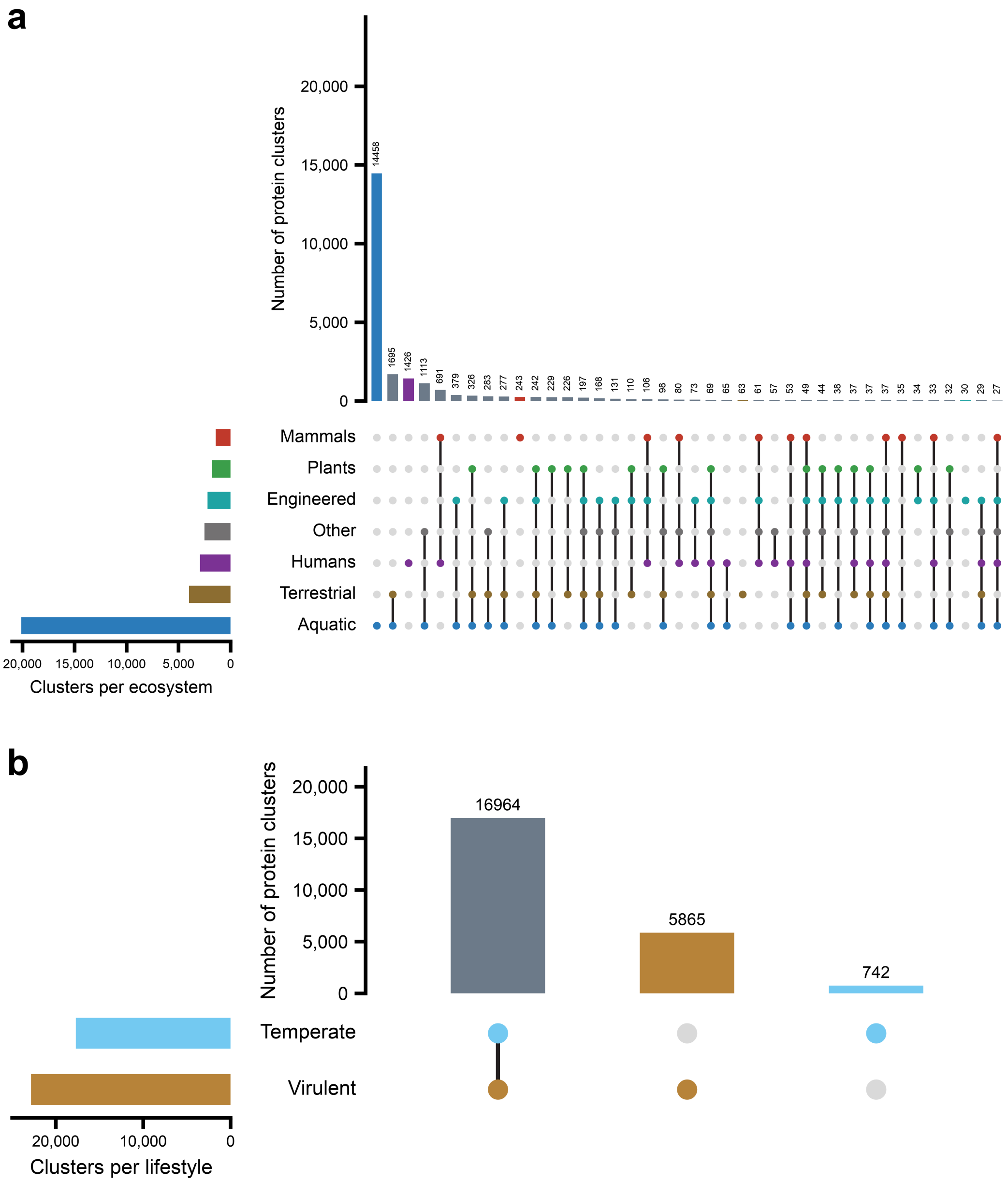


**Extended Data Figure 4. Sharing of small-protein clusters across ecosystems and phage lifestyles.** **a.** UpSet plot of cluster intersections across ecosystems. **b.** UpSet plot of intersections between predicted temperate and virulent phages. Analyses include clusters with at least ten members.

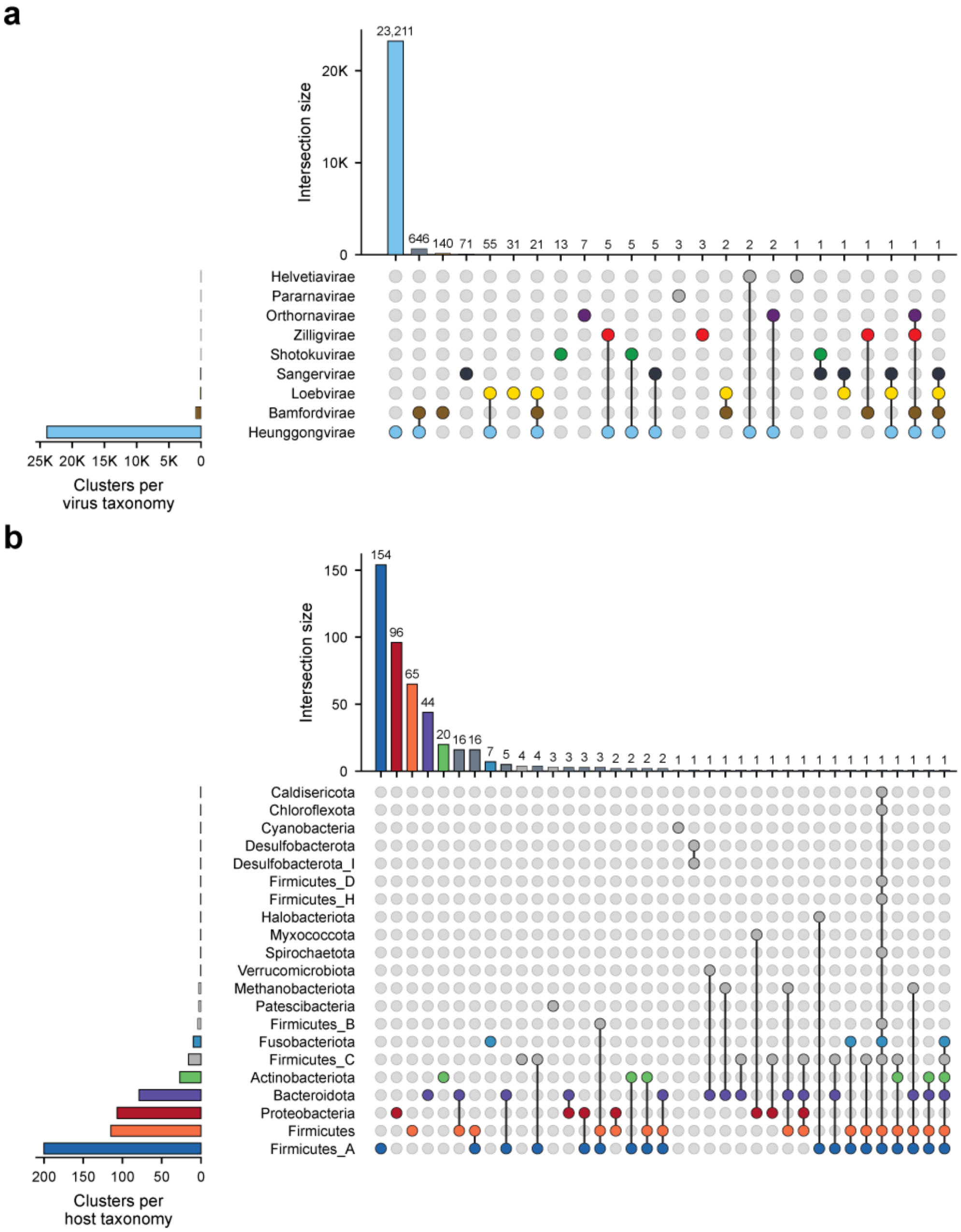



**Extended Data Figure 5. Sharing of small-protein clusters across viral and host taxonomic assignments. a.** UpSet plot of cluster intersections across viral taxonomic groups. **b.** UpSet plot of intersections across assigned host taxonomic groups. Analyses include clusters with at least ten members.

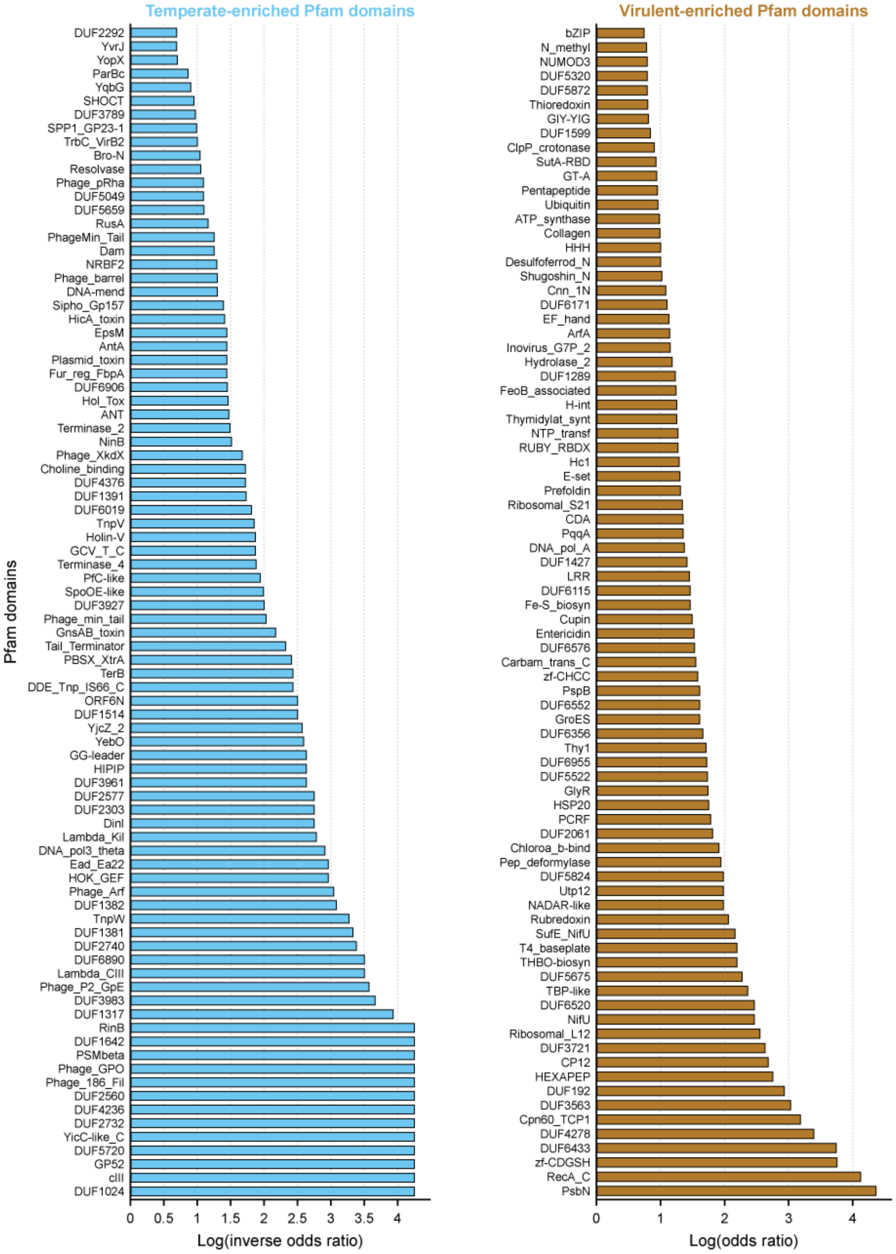


**Extended Data Figure 6. Pfam domain associations with phage lifestyle.** Log-transformed odds ratios for domains enriched in temperate phages (left, light blue) and virulent phages (right, brown). Odds ratios below one were inverted before log transformation.

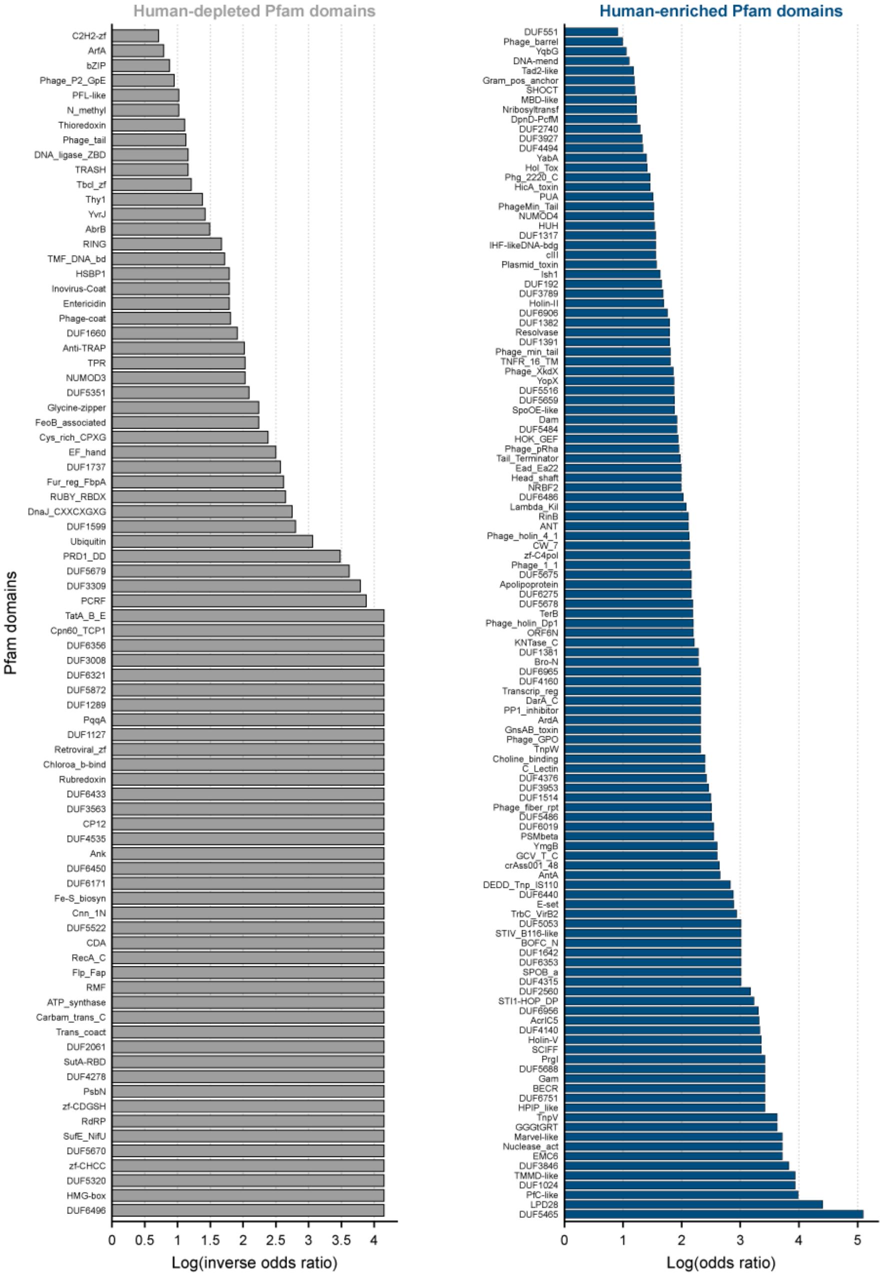


**Extended Data Figure 7. Pfam domain associations with the human ecosystem.** Log-transformed odds ratios for domains depleted in human-associated viruses (left, grey) and enriched in human-associated viruses (right, dark blue). Odds ratios below one were inverted before log transformation.

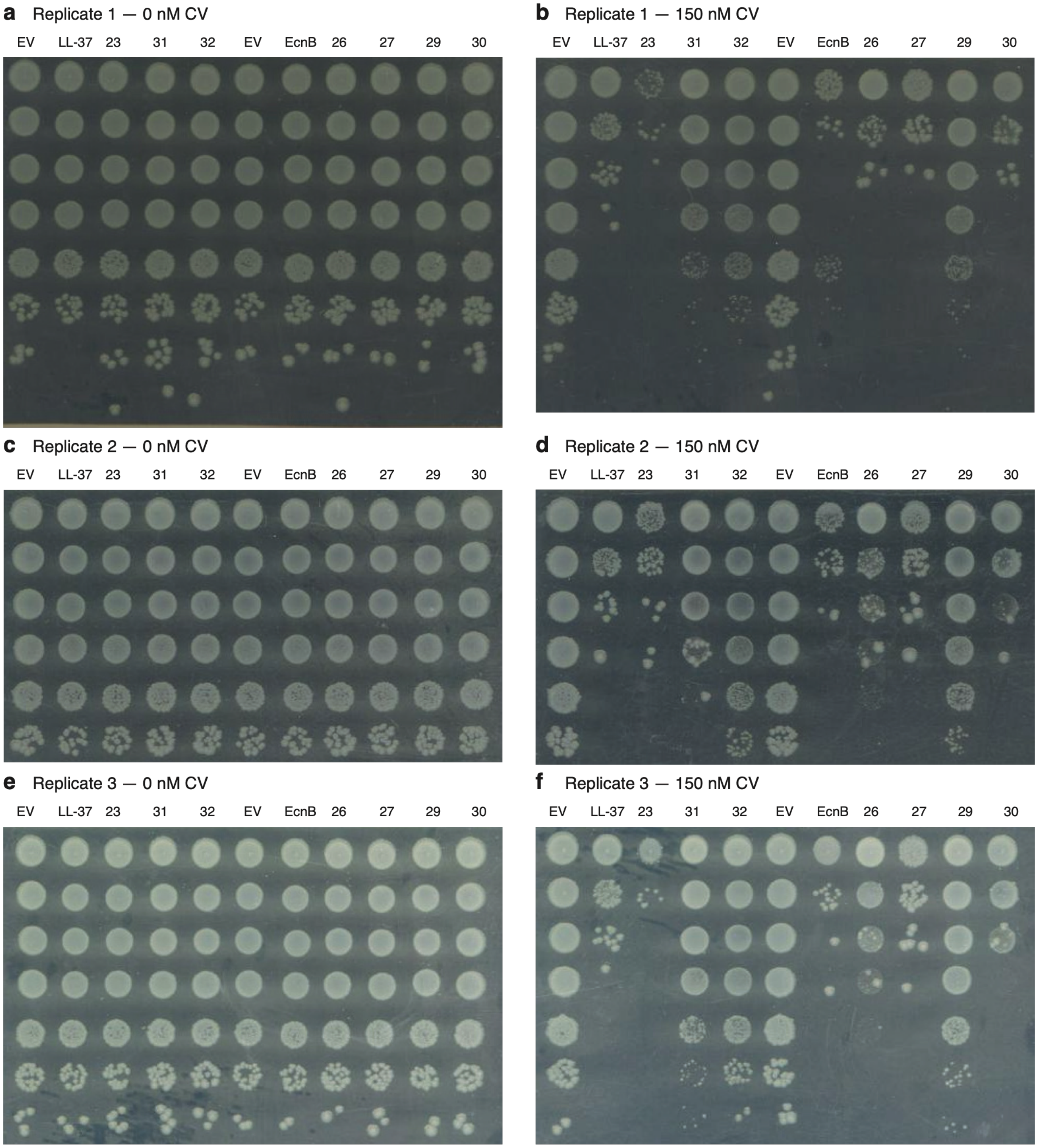


**Extended Data Figure 8. Paired induced and uninduced growth assays for candidate AMPs and entericidins.** **a, b.** Replicate 1. **c, d.** Replicate 2. **e, f.** Replicate 3. Left panels show plates without crystal violet; right panels show plates with 150 nM crystal violet. Cultures were standardized to $OD_{600} = 0.4$ before serial dilution and spotting. Columns retain source construct identifiers: AMPs 23, 31 and 32 (AMPs A, B and C, respectively), and entericidins 26, 27, 29 and 30. These entericidin constructs correspond to A, B, C and D, respectively. EV, empty-vector backbone; EcnB, bacterial entericidin B with its native signal peptide. AMP and entericidin assays were each performed in three independent biological experiments ($n = 3$). Dilution increases from top to bottom. Images retain the crops and orientation shown in the source slides. Complete embedded photographs and panel provenance are provided in **Supplementary Data 9.**
