## Supplementary_Information for "Protein language model classification of microbial and viral small proteins uncovers phage antimicrobial peptides and entericidins"

*Correspondence: cronda@berkeley.edu


**Supplementary Data 1–8** are deposited at https://doi.org/10.5281/zenodo.24432088.

Benchmark partitions and the trained PhageMiniProt model are archived separately at https://doi.org/10.5281/zenodo.23019368.

Additional assay source photographs and panel provenance are supplied separately in Supplementary Data 9. The host strain for these assays was E. coli K-12 MG1655. Entericidin constructs 26, 27, 29 and 30 correspond to entericidins A, B, C and D, respectively (tested-peptide key in Supplementary Data 7). AMP constructs 23, 31 and 32 correspond to AMPs A, B and C, respectively.

Supplementary Table 1 Key resources

| Reagent or resource | Source | Identifier |
| --- | --- | --- |
| ***Bacterial and virus strains*** | | |
| E. coli K-12 MG1655 | Lab stock / CGSC | Lab Stock |
| IMG/VR v4.0 uncultivated virus genomes | Camargo et al., 2023 | https://img.jgi.doe.gov/vr |
| IMG/VR v3 (negative-set source) | Roux et al., 2021 | https://img.jgi.doe.gov/vr |
| Early-Life Gut Virome (ELGV) | Zeng et al., 2024 | figshare: 10.6084/m9.figshare.21901557.v2 |
| ***Chemicals, peptides, and recombinant proteins*** | | |
| Kanamycin | Aldrich | 60615-25G |
| Crystal violet | Aldrich | C6158-50G |
| Codon-optimized AMP / entericidin DNA fragments | Twist Bioscience | This paper |
| ***Deposited data*** | | |
| Metagenomic / MetaRibo-Seq reads (reuse) | Fremin et al., 2020 | NCBI BioProject: PRJNA510123 |

| Reagent or resource | Source | Identifier |
| --- | --- | --- |
| PhageMiniProt predictions (FASTA + metadata) | This paper | Supplementary Data 1–2 |
| HMP-II MetaMiniProt / GMSC predictions | This paper | Supplementary Data 3 |
| Signal-peptide, AMP, entericidin, ELGV tables | This paper | Supplementary Data 4–8 |
| Additional AMP and entericidin assay photographs and panel provenance | This paper | Supplementary Data 9 |
| Fremin gp40K small phage genes | Fremin et al., 2022 | — |
| GMSC small-protein catalog | Duan et al., 2024 | https://gmsc.big-data-biology.org |
| AMPSphere | Santos-Júnior et al., 2024 | https://ampsphere.big-data-biology.org |
| Pfam-A (release 30) | El-Gebali et al., 2019 | http://pfam.xfam.org |
| PDB (Foldseek target) | wwPDB | https://www.rcsb.org |
| ***Software and algorithms*** | | |
| PhageMiniProt / MetaMiniProt | This paper | github.com/bfremin-igi/PhageMiniProt; huggingface.co/spaces/bfremin/MiniProt; Benchmark/model archive: 10.5281/zenodo.23019368 |
| ESM-2 (esm2_t6_8M_UR50D) | Lin et al., 2023 | github.com/facebookresearch/esm |
| XGBoost | Chen & Guestrin, 2016 | github.com/dmlc/xgboost |
| MetaProdigal / Prodigal | Hyatt et al., 2010, 2012 | github.com/hyattpd/Prodigal |
| SmORFinder | Durrant & Bhatt, 2021 | github.com/mdurrant/SmORFinder |
| CD-HIT v4.8.1 | Li & Godzik, 2006 | github.com/weizhongli/cdhit |
| MMseqs2 | Steinegger & Söding, 2017 | github.com/soedinglab/MMseqs2 |
| DIAMOND | Buchfink et al., 2015 | github.com/bbuchfink/diamond |
| HMMER v3.3.2 (hmmscan) | Eddy, 2009 | http://hmmer.org |
| RNAcode | Washietl et al., 2011 | github.com/ViennaRNA/RNAcode |

| Reagent or resource | Source | Identifier |
| --- | --- | --- |
| SignalP-6.0 | Teufel et al., 2022 | services.healthtech.dtu.dk/services/SignalP-6.0 |
| TMHMM | Krogh et al., 2001 | services.healthtech.dtu.dk/services/TMHMM-2.0 |
| PhaTYP | Shang et al., 2023 | github.com/KennthShang/PhaBOX |
| Macrel | Santos-Júnior et al., 2020 | github.com/BigDataBiology/macrel |
| AmPEP | Bhadra et al., 2018 | github.com/tlatkowski/AMP |
| MAFFT v7.525 | Katoh et al., 2002 | mafft.cbrc.jp/alignment/software |
| FastTreeMP v2.1.11 | Price et al., 2010 | microbesonline.org/fasttree |
| Iroki | Moore et al., 2020 | www.iroki.net |
| Foldseek (Release 10-941cd33) | van Kempen et al., 2024 | github.com/steineggerlab/foldseek |
| AlphaFold2 | Jumper et al., 2021 | github.com/google-deepmind/alphafold |
| iPhoP | Roux et al., 2023 | bitbucket.org/srouxjgi/iphop |
| geNomad | Camargo et al., 2024 | github.com/apcamargo/genomad |
| CheckV | Nayfach et al., 2021 | bitbucket.org/berkeleylab/checkv |
| Trim Galore v0.4.0 / Cutadapt v1.8.1 | Martin, 2011 | github.com/FelixKrueger/TrimGalore |
| Super-Deduper v1.3.2 | Petersen et al., 2015 | github.com/s4hts/HTStream |
| MEGAHIT v1.2.9 | Li et al., 2015 | github.com/voutcn/megahit |
| Bowtie / Bowtie2 v2.5.4 | Langmead et al., 2009, 2012 | github.com/BenLangmead/bowtie2 |
| BEDTools | Quinlan & Hall, 2010 | github.com/arq5x/bedtools2 |
| Linear mixed model (richness ~ DOL × birth mode) | This paper | https://www.statsmodels.org/stable/index.html |
